# A pilot-passengers LINE system generates chromatin and cis-regulatory variation in a fungal pathogen

**DOI:** 10.64898/2026.12.07.771817

**Authors:** Ivona Glavincheska, Elza Neau, Cecile Lorrain

## Abstract

Transposable elements (TEs) are potent drivers of genome evolution, generating structural, epigenomic and regulatory variation. Yet uncontrolled transposition threatens genome integrity, prompting the evolution of host defences, including cytosine methylation (5mC), that constrain TE activity. These defences are repeatedly lost across eukaryotes, but the genomic and regulatory consequences of their loss remain poorly understood. In *Zymoseptoria tritici*, the DNA methyltransferase Dim2 was recently inactivated during the pathogen’s global spread. Here, we investigated the impact of reduced 5mC through an evolve-and-resequence approach applied to isogenic *dim2*-functional and *dim2*-deficient strains. Loss of 5mC unleashed a pilot-passengers LINE system in which a single autonomous element mobilized hundreds of non-autonomous copies. LINE insertions remodelled flanking chromatin states and increased neighbouring gene expression, while point mutations showed no comparable effect. Hypomethylated lines showed the greatest increases in growth carrying capacity, potentially associated with a recurrent LINE insertion upstream of an oxidoreductase-like gene with increased expression. In 1,570 natural genomes, both pilot and passengers expanded with the pathogen geographic spread, with recurrent insertions at adaptatively-relevant loci. We further traced known promoter insertions conferring multidrug resistance through efflux-pump overexpression to passenger LINEs, providing direct evidence that TEs are major drivers of fungal pathogen adaptation.

## Introduction

Transposable elements (TEs) are mobile DNA sequences that constitute a substantial fraction of most eukaryotic genomes^1–4^. TEs comprise two major classes including retrotransposons, which transpose through an RNA intermediate, and DNA transposons, which mobilize through DNA intermediates^3^. TE activity generates genomic variation at multiple levels. New insertions can disrupt coding sequences, introduce regulatory sequences near genes and provide substrates for structural rearrangements^5–7^. Host genomes constrain this TE mutagenic potential through defence mechanisms that silence or mutate TEs, including repressive histone modifications (e.g. histone H3K9 methylation and histone H3K27 methylation) and DNA methylation (e.g. 5-methylcytosine)^8^, small RNA pathways^9,10^ and, in many fungi, repeat-induced point mutation (RIP), which inactivates duplicated sequences by introducing C-to-T transitions during the sexual cycle^11^. These defences are evolutionarily labile, and DNA methyltransferases in particular are lost repeatedly across eukaryotes, including in several fungal lineages^12,13^. The loss of these defences can release transposition^14,15^, as illustrated by the bursts of retrotransposition observed in *Arabidopsis thaliana* mutants deficient in DNA methylation^16,17^. However, transposition also depends on the enzymatic machinery of autonomous elements. Most TE copies in a genome are truncated or mutated, and transposition activity is often concentrated in a small number of intact source copies, as demonstrated for retrotransposition-competent L1 long interspersed nuclear elements (LINEs) in humans^18^. These autonomous L1 elements encode an ORF2 protein with endonuclease (EN) and reverse transcriptase (RT) activities, which together mediate L1 integration into the host genome^19^. Non-autonomous elements lack coding capacity but retain the sequences recognised by the enzymes of autonomous elements, and can therefore be mobilised in trans^20,21^. TE mobilisation thus depends on both host defences and TE-intrinsic properties, yet how this interplay generates genomic variation remains poorly understood.

TE insertions can influence the expression of neighbouring genes both through their regulatory sequences and through the chromatin modifications associated with their presence^22^. TEs carry promoters, enhancers and transcription factor binding sites that can act as cis-regulatory elements and modulate the expression of adjacent genes^22^. Numerous cases of TE-mediated changes in gene expression have been documented, notably insertions that increase the expression of genes involved in pesticide resistance, such as an insecticide-detoxification gene in *Drosophila melanogaster*^23^ and an efflux transporter gene in the fungal wheat pathogen *Zymoseptoria tritici*^24,25^. At a larger scale, TE-derived sequences can even contribute to gene regulatory networks of animals by providing binding sites for host transcription factors^26^. However, the regulatory effects of TE insertions are not limited to the sequences they introduce. Host silencing mechanisms directed against TEs can also repress TE-derived regulatory sequences and extend repressive chromatin into flanking regions, thereby affecting neighbouring genes without disrupting their coding sequences^27^. These effects can underlie phenotypic variation, ranging from the silencing of neighbouring genes by heterochromatin spreading from TE insertions to variable TE methylation states that produce phenotypic differences among individuals^28–30^. Yet the chromatin and transcriptional consequences of TE insertions vary between TE families and genomic contexts^22,28^, and how mobilised TEs reshape local chromatin and affect neighbouring gene expression therefore remains difficult to assess.

Here, we investigated how the relaxation of host defence influences TE mobilisation and whether newly mobilised insertions alter local chromatin states and neighbouring gene expression, in the fungal wheat pathogen *Z. tritici*. The spread of *Z. tritici* from the Fertile Crescent into wheat-growing regions worldwide, was accompanied by successive, population-specific waves of TE expansion, alongside a weakening of genome defence and an increased proportion of intact TE copies^31,32^. This pattern is associated with the inactivation of Dim2, the main *de novo* DNA methyltransferase in this species, which remains functional in strains from the centre of origin but was lost in populations established worldwide^33^. This natural variation provides an opportunity to investigate the consequences of relaxed TE silencing, although differences in TE content, RIP history and genetic background among natural isolates impeded causal inference so far. To assess how DNA methylation constrains the activity of endogenous TEs in *Z. tritici*, we compared isogenic *dim2*-functional (i.e. methylated) and *dim2*-deficient (i.e. hypomethylated) strains in four *Z. tritici* genetic backgrounds. We propagated these strains through a serial-transfer evolution experiment and used long-read sequencing to identify new TE insertions and profile DNA methylation in the evolved lines. We characterised the chromatin states (H3K9me3, H3K27me3 and H3K4me2) associated with new insertions and assessed their effects on neighbouring gene expression. Finally, we examined the distribution of the experimentally mobilised TE families across 1,570 genomes sampled worldwide^32^ to determine whether the patterns observed during mitotic propagation applied in natural populations.

## Results

### Loss of TE methylation creates a permissive state for transposition

In *Z. tritici*, the DNA methyltransferase Dim2 is functional in isolates from the centre of origin and inactivated in most populations established during the global spread of the pathogen (Fig 1a,b)^31,33^. To compare methylated and hypomethylated strains while controlling for genetic background, we generated isogenic *dim2*-functional (+*dim2*) and *dim2*-deficient (-*dim2*) pairs in four genetic backgrounds (Fig. 1c). We deleted *dim2* in IR01_48b and restored it in ST99CH_3D7 complementing the two previously published pairs, IR01_26b/IR01_26bΔ*dim2* and IPO323/IPO323::*dim2* (Fig 1d, Supplementary Tables 1,2)^33^. 5mC profiling of the four pairs of strains confirmed the genome-wide 5mC significantly decreasing upon *dim2* deletion (from 11.5-12.2% to 6.0-7.1%) and increasing upon complementation (from 3.8-3.9% to 12.3-12.4%)(Supplementary Table 2; Fig 1e). At TE loci, 5mC decreased from ∼39-49% to ∼11-22% upon deletion and increased from ∼4-5% to ∼48-50% upon complementation, while 5mC levels in coding and intergenic regions remained unchanged (Fig. 1e; Supplementary Fig. 1a; Supplementary Table 2). Dim2-dependent 5mC affected 80-90% of TE copies longer than 500 bp, predominantly among LTR, LINE and TIR elements (Supplementary Fig. 1b-d). TE classification and copy length together explained 44% of the model-partitioned variation in methylation change among individual copies (95% bootstrap CI, 40-48%; Supplementary Fig. 1b-d).

**Figure 1.**
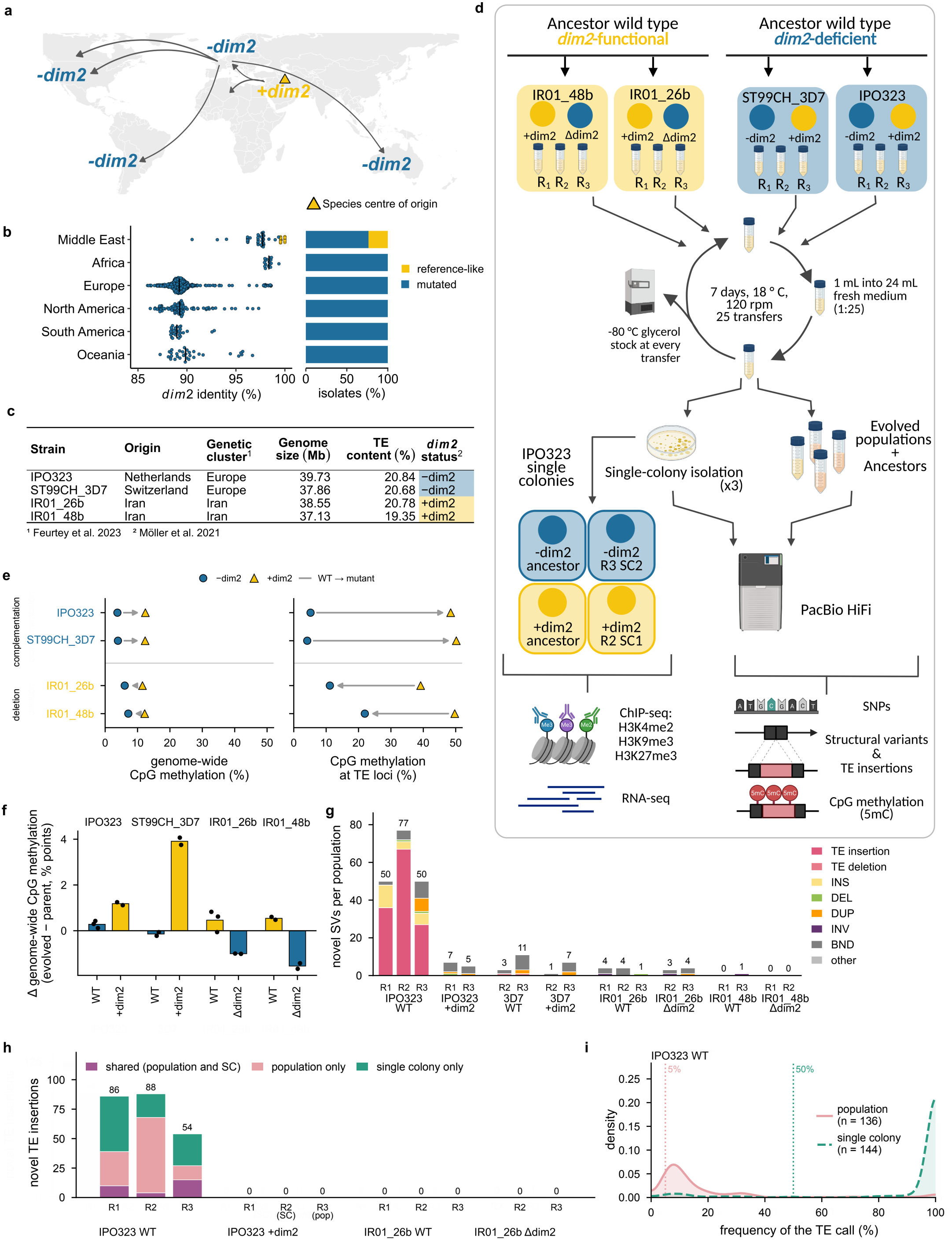
The recent loss of Dim2 in *Zymoseptoria tritici* creates a permissive state for transposition. **a)** The loss of function of dim2 follows the global spread of the pathogen. **b)** Intact dim2 genes were found in populations closest to the species’ center of origin. **c)** Strains used for this study and their characteristics. **d)** Evolution experimental design. Created with BioRender. Lorrain, C. (2026) https://BioRender.com/prnzwvq**. e)** Dim2-dependent CpG methylation in the four isogenic pairs. Mean CpG methylation genome-wide (left) and at TE loci (right). Arrows connect each wild-type parent to its mutant. Circles mark strains without functional dim2, and triangles indicate strains with functional dim2. Both comparisons used a two-sided paired t-test across the four genetic backgrounds (n = 4; p = 0.005). **f)** Stability of Dim2-dependent methylation during experimental evolution. The change in genome-wide CpG methylation of each evolved population relative to its parent, shown per line. Bars show the mean of the replicate populations, dots individual replicates, and colour the dim2 status of the line. **g)** New structural variants (SVs) in the evolved populations. Novel SVs per population (replicate lines R1-R3), stacked by category; numbers above the bars are totals. *TE insertions and deletions:* annotations include TEs identified both by alignment of the pbsv-identified SV to the TE consensus and by TrEMOLO. *INS, DEL, DUP, INV:* the remaining pbsv SVs, by type. *BND:* breakend junctions. SVs are novel if present in the population and absent from the parent in the joint pbsv call. **h)** TE insertions shared between populations and single colonies of the same replicate for the four lines with sequenced single colonies. *Shared:* single-colony insertions with a TE call in the population within 10 bp, at any read support. *Single colony only:* the remaining single-colony insertions. *Population only:* population insertions with no TE call in the single colony within 10 bp. **i)** Frequency of novel TE calls in IPO323 WT populations (solid) and single colonies (dashed), replicates pooled. Kernel density (bandwidth 3 percentage points, reflected at 0% and 100%); n = number of calls. Dotted lines: the frequency cut-offs applied to all counts (5% in populations, 50% in single colonies).

We next investigated how 5mC regulates TE mobilisation across different genetic backgrounds. We propagated three replicate spore populations of each of the eight parental strains through ∼116 mitotic generations under optimal *in vitro* growth conditions (Supplementary note 2). We generated long-read sequencing of the evolved spore populations to profile 5mC and genomic variation (Fig. 1b; Supplementary Fig. 2; Supplementary Fig. 3). The 5mC contrast of the parental +*dim2*/-*dim2* pairs persisted throughout the mitotic propagation, with evolved +*dim2* lines retaining 10.2-16.4% genome-wide 5mC against 3.7-5.7% in -*dim2* lines (Fig. 1f; Supplementary Fig. 3a; Supplementary Table 3). Point mutation accumulation varied among genetic backgrounds, with no consistent association with *dim2* status (Supplementary Fig. 2a). However, the mutational spectra differed markedly between backgrounds. In IPO323 and ST99CH_3D7, methylated lines showed a strong bias towards transitions in a CpA context (98-100% of mutations), with 81.82-91.67% of mutations mapping within annotated TEs, compared with ∼17% expected based on the genomic distribution of C and G sites (Supplementary Fig. 2b,c). Conversely, IR01_26b accumulated few mutations regardless of *dim2* status, while IR01_48b accumulated predominantly CpG and CpT transitions, with similar rates in *+dim2* and *-dim2* lines (Supplementary Fig. 2b,c). The distribution of *de novo* TE insertions revealed a different pattern (Fig. 1g; Supplementary Fig. 3b-d). No *de novo* TE insertions were detected in methylated lines across the four genetic backgrounds (Fig. 1g,h; Supplementary Fig. 3b-d). In hypomethylated lines, TE mobilisation was detected exclusively in IPO323, where TE-derived variants accounted for the majority of newly arising structural variants, although individual insertions largely remained at frequencies below 20% in the evolved populations (Fig. 1g-i; Supplementary Fig. 3c,d). To further assess the presence of low-frequency insertions, we sequenced individual colonies isolated from the IPO323 and IR01_26b evolved populations. Hypomethylated IPO323 colonies carried 24-57 insertions each, but no new insertions were detected in methylated IPO323 or in either methylation state of IR01_26b (Fig. 1h; Supplementary Fig. 3d). Together, these results identify 5mC as an effective constraint on TE mobilisation in *Z. tritici*. TE mobilisation following hypomethylation was restricted to a single genetic background, indicating that loss of 5mC alone is insufficient to trigger transposition and that mobilisation additionally depends on the presence of active TE families.

### A pilot-passengers LINE system drives transposition during mitotic propagation in *Z. tritici*

Mobilisation in hypomethylated IPO323 involved a limited number of source TEs. We recovered 224 unique insertions across evolved lines, all belonging to four LINE families^34^, with family_148 contributing 196 insertions and families 164, 1222 and 1058 contributing 17, 8 and 3 insertions, respectively (Fig. 2a). Clustering insertions by pairwise sequence identity resolved distinct source-copy groups (Fig. 2b). We identified fifteen source-copy groups with ≥99% internal identity and 74% to 85% sequence identity between groups (Fig. 2b; Supplementary Fig. 4a). Fourteen of the fifteen groups matched at least one pre-existing locus of the parental genome, and most were recovered from two or three evolved lines (Supplementary Fig. 4b-e). Multiple LINE copies were therefore mobilized in the IPO323 parent, with more than half of all insertions attributed to a single group (Fig. 2b; Supplementary Fig. 4a).

**Figure 2.**
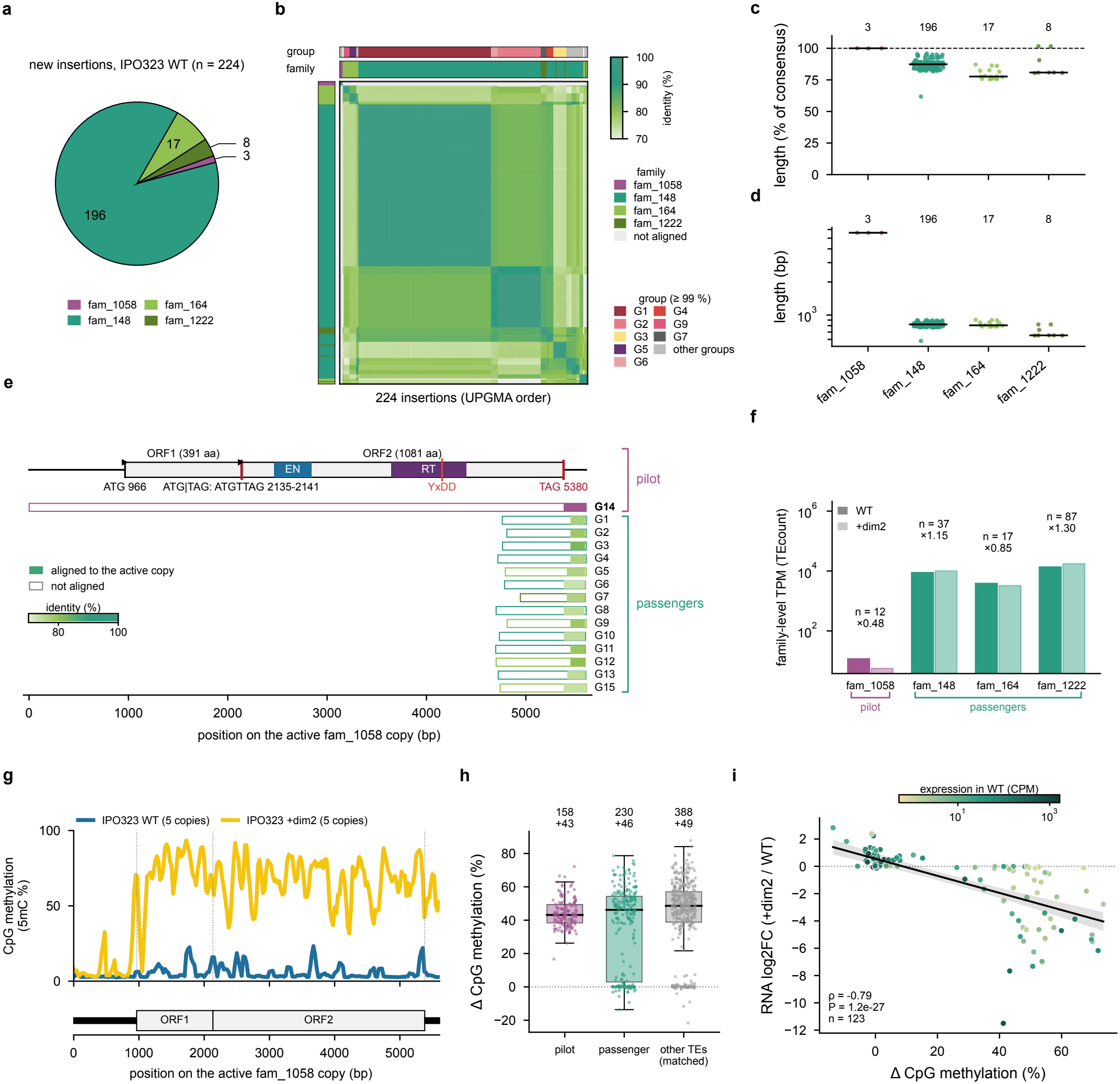
Classification of new TE insertions in IPO323 WT. **a)** TE family of the unique new insertions recovered from the IPO323 evolved populations and single colonies. **b)** Pairwise blastn identity between the 224 insertions, in UPGMA order (distance = 1 - (identity x coverage)); grey = pairs aligned over < 80% of the shorter sequence. Side strips = TE family and sequence group; the seven largest groups are coloured, the rest are grey. **c, d)** Insertion length as a percentage of the family consensus (**c**) and in bp on a log scale (**d**); dots = insertions, bar = median, numbers = insertions, dashed line = full-length consensus. **e)** Structure of the G14 (fam_1058) consensus: ORF1 and ORF2 with their endonuclease (EN) and reverse-transcriptase (RT) domains and the YxDD motif; triangles = ATG start codons, bars = stop codons. Below, scaled outlines per sequence group consensus aligned on the fam_1058 axis by its 3’ match; filled = the sequence aligning to the fam_1058 insertions, coloured by blastn identity, labels = sequence group and pilot/passenger classification. **(f)** TPM summed over the expressed copies (≥ 1 CPM in ≥ 2 of 3 replicates) of the pilot (fam_1058) and passenger (fam_148, fam_164, fam_1222) families in the WT and +dim2 parents (log scale, mean of three biological replicates); dark purple and green = WT, pale purple and green = +dim2. Labels = *n* copies, +dim2/WT ratio. **(g)** CpG methylation along the five fam_1058 copies with intact ORF1 and ORF2, IPO323 WT (blue) and +dim2 (yellow). Copies are aligned at their 3’ end and binned at 25 bp. ORF track below. **(h)** Change in CpG methylation per copy (+dim2 - WT) for all pilot and passenger copies in the parent and other-TE control; box = median and interquartile range, whiskers = 1.5 x IQR, dots = copies, numbers = *n* and median. **(i)** Passenger copies expressed in the WT parent, shrunk RNA log2 fold change (+dim2/WT) against the change in CpG methylation, coloured by expression in WT; line = ordinary least-squares fit, band = its 95 % CI; two-sided Spearman ρ = −0.79, *P* = 1.2 x 10⁻^27^.

Among these source elements, most insertions were full length relative to the consensus of their own family (Fig. 2c-d) but only one had an intact coding sequence for transposition machinery (Fig. 2e; Supplementary Fig. 4c,d). Group G14, comprising the three family_1058 insertions of ∼5kb, encoded ORF1 (391 aa) and ORF2 (1,081 aa) containing both EN and RT domains and the canonical YxDD motif of the RT active site required for autonomous transposition (Fig. 2e; Supplementary Fig. 4c,d). In our experimental evolution, IPO323 was the only strain carrying intact family_1058 copies (5/179 copies genome-wide). Copies in ST99CH_3D7, IR01_26b and IR01_48b (144, 63 and 65, respectively) harboured premature stop codons in ORF1 or ORF2 (Supplementary Fig. 5, Supplementary Table 4). In the remaining 221 insertions, all shorter than 1 kb, the longest ORF ranged between 40 and 120 aa and encoded neither domain (Fig. 2c-e; Supplementary Fig. 4c,d). The 3’ end of these short elements aligned to ∼150 bp of the family_1058 3’ UTR (Fig. 2e), but showed low similarity to the remainder of the sequence and to other TEs genome-wide (sequence similarity <70%, Supplementary Table 5). A genome-wide search for this 150-bp sequence identified 410/412 matches located specifically on copies of the four mobilised LINE families (Supplementary Fig. 4f, Supplementary Table 5). These results indicate that the short elements belong to distinct families rather than representing truncated derivatives of the autonomous element. Mobilisation occurred only in the strain carrying an intact autonomous LINE (the pilot), consistent with shorter elements acting as non-autonomous passengers that depend on its transposition machinery.

We next compared expression and methylation of pilot and passengers in hypomethylated and methylated IPO323 (Supplementary Fig. 6). In the hypomethylated parent, we detected expression of at least 12 of the 179 pilot copies (≥ 1 CPM), five that carried an intact ORF1 and ORF2, and three were identical copies matching the insertions that transposed in the evolved lines. Cumulative expression of the pilot copies in the IPO323 WT parent was in the 3rd percentile of expressed genes (average 0.97 TPM per detected copy), whereas 138 of the 307 passenger copies were expressed at the 92nd percentile of genes (190 TPM)(Supplementary Fig. 6a-c). Upon 5mC restoration, every pilot copy gained methylation, extending across ORF1 and ORF2 while largely sparing the 5’ UTR in intact copies (Fig. 2f-i; Supplementary Fig. 6d). This was accompanied by a twofold reduction in overall pilot transcript abundance (log₂FC = −0.99, padj < 0.001) (Fig. 2f). By contrast, methylation of the passengers was bimodal and targeted non-expressed copies and copies with lower expression levels (Fig. 2h,i). Of the 138 expressed passenger copies in IPO323 WT, 77 gained no 5mC upon complementation (Fig. 2h; Supplementary Fig. 6d), and passenger expression was maintained, with 97 copies still expressed and cumulative expression slightly increased (log₂FC +0.20, padj < 0.001)(Fig. 2f; Supplementary Fig. 6; Supplementary Table 5). Across individual copies of passengers, methylation gain and the change in expression were negatively correlated (Spearman’s ρ = −0.79, *P* = 1.2 × 10^-27^; Fig. 2i). Passenger copies remained transcriptionally active in the methylated parental strain, yet generated no new insertions during experimental evolution (Fig. 1g,h), consistent with a dependence on autonomous pilot copies. Together, these results identify a pilot-passengers LINE system in *Z. tritici*, in which a single autonomous element sustains the mobilisation of three non-autonomous families. The activity of this single element rapidly generated dozens of new insertions, providing a substantial source of genomic variation with potential consequences for chromatin organisation and gene regulation.

### LINE activity mediates local chromatin states modifications that extend to neighbouring regions

To assess the potential mutational consequences of LINE mobilisation, we first examined the genomic distribution of new insertions. Of the 224 new insertions, 82% were located within TE-rich regions, against ∼20% expected under random placement, whereas only 13 fell within genes (138 expected) (Fig. 3a; Supplementary Fig. 7). Consistently, insertion sites were enriched in H3K9me3 and depleted of H3K4me2 relative to random genomic positions (z = 13.8 and −6.1, *P* = 0.001), and did not differ from random positions within other TEs (Fig. 3b; Supplementary Fig. 7g,h). New insertions therefore accumulated predominantly within TE-rich heterochromatin compartments.

**Figure 3.**
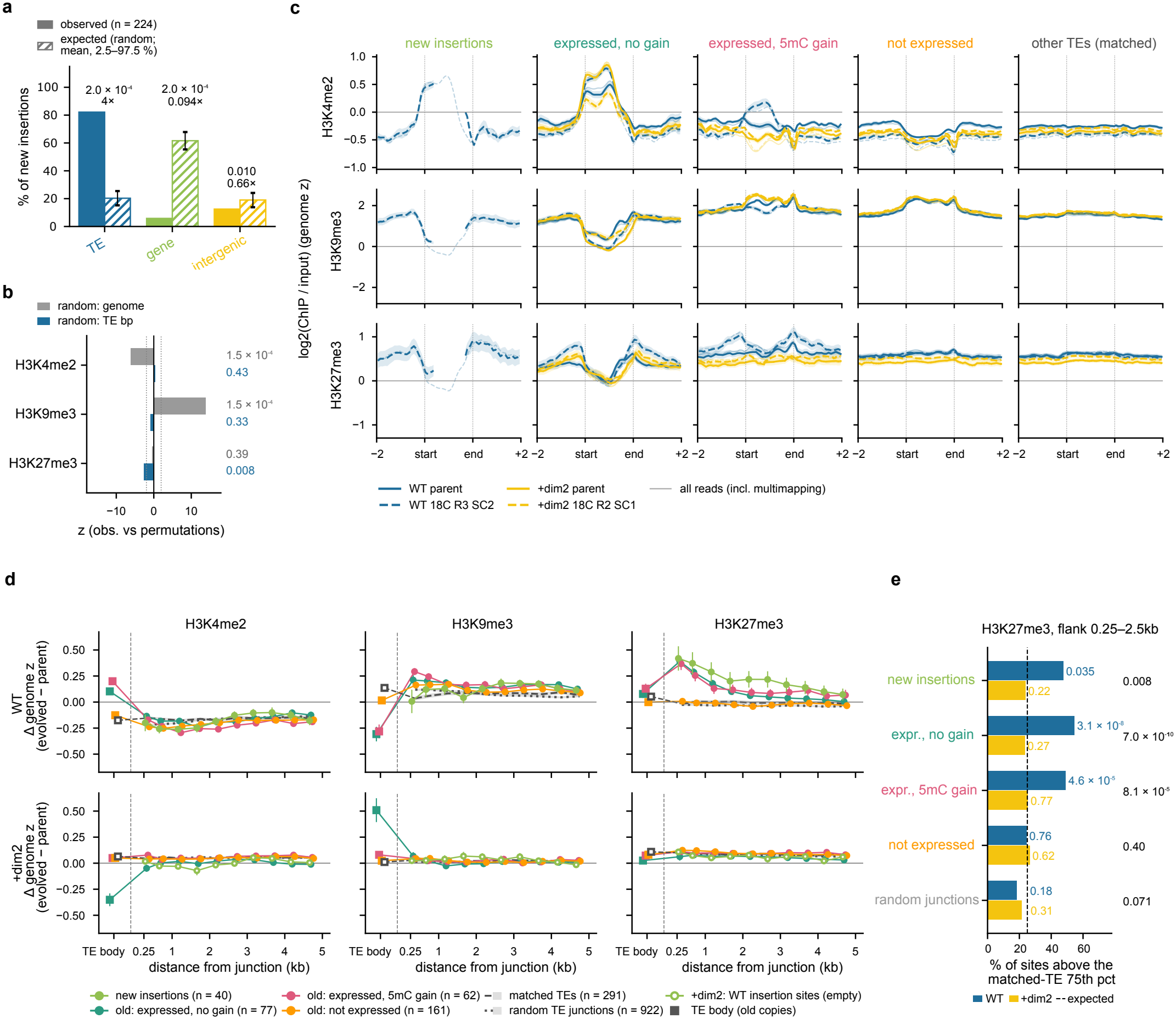
New LINE insertions accumulate in TE-rich heterochromatin, carry an active chromatin signature and are associated with H3K27me3 gain in their flanks. **a)** Genomic context of the 224 new insertions found in evolved IPO323 WT: percentage in TEs, genes and intergenic, observed and expected for sites placed at random over the genome (regioneR, 10,000 permutations; expected = mean and 2.5–97.5 % range). Numbers = permutation *P* and fold enrichment, adjusted by Benjamini-Hochberg. **b)** Overlap of the same sites with consensus peaks (≥ 2 of 3 replicates) of each mark in the WT parent, as the z score against 10,000 genome randomizations, over the whole genome and over TE base pairs only; right-hand column = the permutation *P* of each bar, adjusted over the three marks within each universe with Benjamini-Hochberg. Groups in **c–e**: new insertions (40 sites), pre-existing passenger copies split by expression in the WT parent and by 5mC gain in +dim2 (77, 62 and 161 copies), matched other TEs (291). **c)** Chromatin profiles of each group in the four lines (parents solid, evolved colonies dashed), each library on its own assembly; the new-insertion sites exist only in WT R3 SC2, so it is drawn for that line only. Rows = marks, columns = groups; x = distance from the copy (2-kb flanks, body scaled to 30 strand-oriented bins); solid = unique reads (MAPQ ≥ 30), translucent = all reads; line and shading = mean ± s.e.m. of the genome z of log2(ChIP/input) per bin. **d)** Change in the flanks after evolution: mean ± s.e.m. of the change in genome z (evolved - parent) log2(ChIP/input) per window, against distance from the junction (0.25–5 kb, both sides pooled), for WT (parent → R3 SC2, top) and +dim2 (parent → R2 SC1, bottom); in +dim2 these sites stayed empty. Left = the body of the pre-existing copies. **e)** Percentage of each group’s sites whose H3K27me3 change in the 0.25-2.5 kb flank exceeds the 75th percentile of the matched TEs’ change in the same genotype, 25% if the group changes like the matched TEs (dashed line), in WT (blue) and +dim2 (yellow). P values next to the bars are Benjamini-Hochberg corrected two-sided Mann-Whitney U test between each passenger group and the matched TEs set. In the right-hand column, the group’s per-site WT-minus-+dim2 change versus the matched set (two-sided Mann–Whitney *U*, Benjamini–Hochberg).

We next examined the chromatin states of new insertions themselves. To establish a reference, we classified the pre-existing copies of the parental genome by their expression and methylation status, into: i) copies expressed and gaining 5mC upon complementation, ii) copies expressed without gaining 5mC, and iii) non-expressed copies (Supplementary Fig. 8). The three categories carried different histone modifications in the parent. Expressed copies without 5mC gain were depleted of H3K9me3 and H3K27me3, whereas non-expressed copies and expressed copies gaining 5mC carried both marks at levels above TE sequence genome-wide (Supplementary Fig. 8b,c). Similarly, new insertions were depleted of H3K9me3 and H3K27me3 and enriched in H3K4me2, in contrast with the expressed copies that gained 5mC and with the non-expressed copies (Fig. 3c). In addition, the hypomethylated evolved line displayed an increase in H3K27me3 in the sequences flanking the 37 new insertions, with 46% of sites in the 0.25-2.5 kb interval exceeding the 75th percentile of matched TE junctions against the 25% expected (P = 0.035)(Fig. 3d,e; Supplementary Fig. 9). The same increase occurred at pre-existing expressed copies, whether or not they gained 5mC (53% and 50%; P = 3.1 × 10⁻⁸ and 4.6 × 10⁻⁵), while non-expressed copies and random TEs flanking regions remained unchanged (P > 0.05)(Fig. 3d,e; Supplementary Fig. 9). Relative to random TE junctions, the gain in H3K27me3 was largest at new insertions (coefficient +0.24 against +0.15 for both classes of expressed copies, P < 0.001; Supplementary Fig. 9b) and decayed with distance while remaining detectable to 5 kb (Supplementary Fig. 9a). The two other marks behaved differently. H3K9me3 increased in the flanks of pre-existing expressed copies without a detectable change at new insertions, and H3K4me2 decreased to a comparable extent at every copy category and at random junctions (Supplementary Fig. 9a,b). In the methylated evolved line, no copy differed from random TE junctions for any mark, including at the positions where insertions had arisen in the hypomethylated line (Fig. 3d,e; Supplementary Fig. 9b,c). Together, these results show that LINE mobilisation modifies the local chromatin landscape of its host genome. New insertions accumulate in TE-rich heterochromatin while retaining the chromatin signature of transcriptionally active elements. A gain of H3K27me3 accompanied active and newly inserted copies in their flanking sequences, within the heterochromatic compartments where these copies reside.

### LINE insertions generate cis-regulatory variation upstream of genes

Although LINE insertions accumulated predominantly within TE-rich regions, a subset occurred within or near genes. Across the evolved lines, 12 insertions were located inside genes, 82 within 3 kb of a gene 5ʹ end and 68 within 3 kb of a 3ʹ end (Fig. 4a). Most genes located within or near LINE insertions were expressed in the parental line (10/12, 57/82 and 46/68 for insertions within, upstream and downstream of genes, respectively), at proportions comparable to those observed genome-wide (Fig. 4b). To determine whether LINE insertions altered gene expression, we compared the transcriptomes of one evolved colony of each genotype with those of their respective parents (Fig. 4c-f). In the hypomethylated evolved colony, the 20 genes with an insertion within 3 kb upstream of their 5ʹ end showed a median log₂ fold change of +0.75 relative to the parental strain, exceeding the distribution obtained from random-site permutations (P < 0.001; Fig. 4c). Of these genes, 18 were significantly upregulated, while none was significantly downregulated (Fig. 4f; Supplementary Fig. 10). This upregulation remained significant relative to control genes set matched for histone marks and TE content (P < 0.001; Fig. 4d). Expression was unaffected by insertions downstream or 3-5 kb upstream of genes, and the single coding-sequence insertion caused reduced expression (Fig. 4c-f). In the methylated colony, the same 20 genes without insertions at these loci, showed no expression shift relative to their parental strain, and their expression differed significantly from the hypomethylated colony (P < 0.001; Fig. 4e). We next investigated whether the observed expression changes reflected a general consequence of mutations accumulated during mitotic propagation by comparing the effects of LINE insertions and SNPs within or near genes (Fig. 4g-j). The hypomethylated evolved colony displayed only six SNPs genome-wide relative to its parent, none within or near a gene (Supplementary Table 7). By contrast, the methylated evolved colony displayed a total of 923 SNPs with the vast majority consisting of CpA transitions in TEs (Supplementary Table 3), and only 32 SNPs occurred within 3 kb upstream of a gene (Supplementary Table 8). These genes showed no significant expression changes relative to random-site permutations, control genes set, or their expression levels in the hypomethylated colony (Fig. 4g-j). Contrary to upstream insertions, SNPs showed no detectable association with changes in neighbouring gene expression.

**Figure 4.**
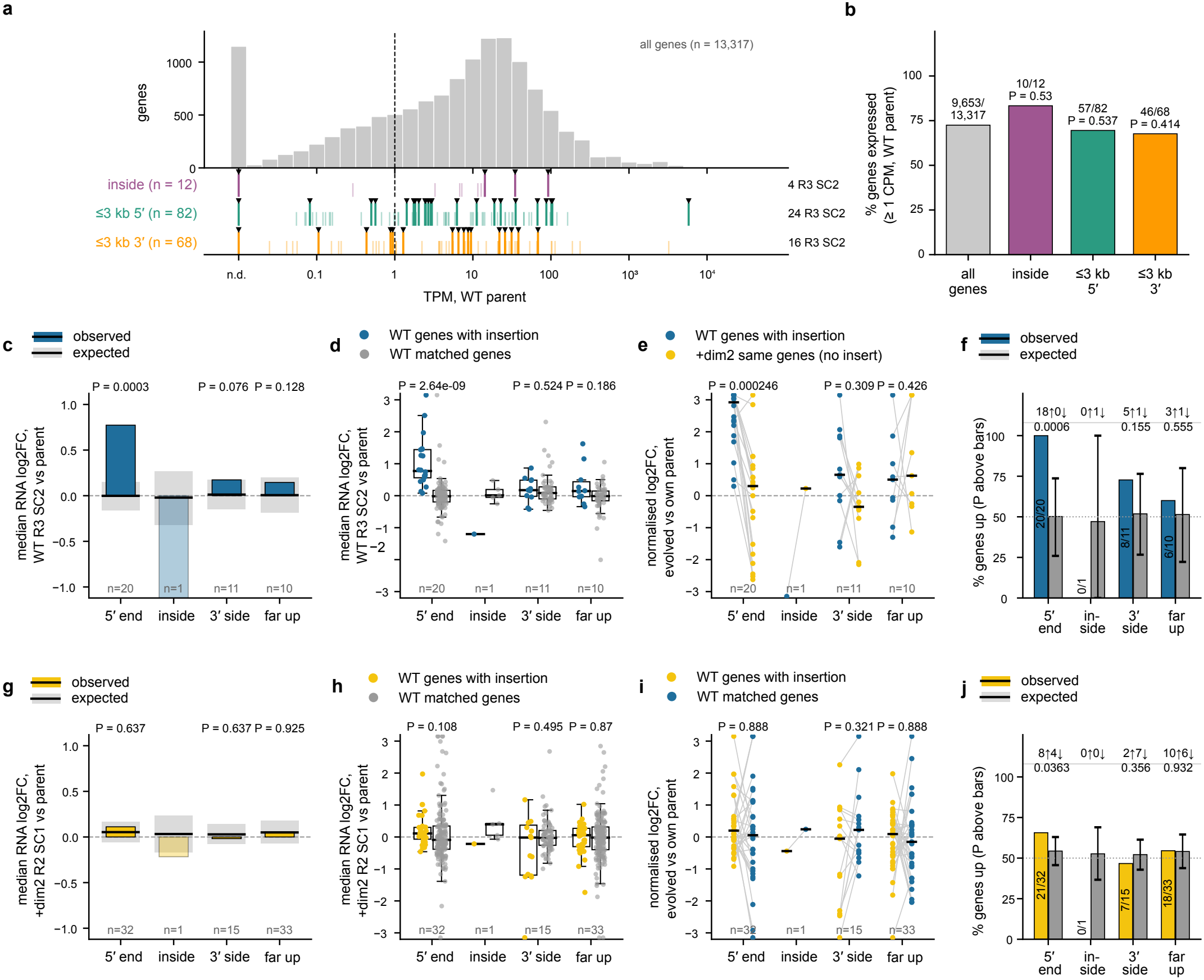
Changes in expression of genes next to the new TE insertions and comparison to SNPs. **a)** Expression of genes in proximity to new TE insertions. Histogram showing expression distribution in IPO323 WT parent genes (TPM, log scale). In purple, green and orange ticks are the expression levels of genes with an insertion inside (13 insertions, 12 genes), within 3kb of their 5’ (66 insertions, 82 genes), or of their 3’ (56 insertions, 68 genes); tall ticks with a triangle show genes at an insertion carried by WT R3 SC2, the colony used for RNA-seq. **b)** Percentage of those genes expressed (≥ 1 CPM in ≥ 2 of 3 replicates) versus all genes (two-sided Fisher’s exact test). **c)** The observed median change in expression of the genes next to the new insertions of WT R3 SC2 relative to the WT-parent (blue bars; log₂ fold change, DESeq2 with ashr shrinkage), by the position of the insertion relative to the gene (5’ end n = 20; 3’ side n = 11; 3-5 kb upstream n = 10), against the null from 1,000 draws of one matched gene per target (line = mean, gray bar = central 95%; pvalues are from two-sided permutation tests). **e)** Each gene in proximity to new insertions in WT R3 SC2 is compared against five matched genes (two-sided Mann–Whitney *U*). **f)** The same target genes in the carrier line and in +dim2 R2 SC1, which lacks these insertions (two-sided Wilcoxon signed-rank on the robust z). **g)** Percentage of genes up-regulated (log₂ fold change > 0) against the resampling null; DESeq2 differentially expressed genes (adjusted *P* < 0.05). **h)** As **c-f** for the new SNPs of +dim2 R2 SC1 (expression in +dim2 R2 SC1 over the +dim2 parent, paired with WT R3 SC2; *n* = 32, 15 and 33). In **c-j**, P values are Benjamini-Hochberg corrected over the position class of a set and test.

The upregulated genes spanned diverse functional categories, including kinases, transporters, metabolic enzymes and proteins of unknown function (Supplementary Table 9). One insertion site recurred independently in hypomethylated evolved lines, 487 bp upstream of a gene encoding a short-chain dehydrogenase/reductase (SDR; ZtIPO323_059140). This gene was significantly upregulated in the evolved line carrying the insertion, whereas methylated lines lacking it showed no change (Supplementary Table 9). The same insertion disrupted the coding sequence of a neighbouring gene of unknown function, whose expression, already near background in the parent, decreased further. Interestingly, hypomethylated evolved lines consistently showed increased carrying capacity (q = 0.028; Supplementary Fig. 11). This is consistent with our experimental evolution design, in which spore populations reached stationary phase during each growth cycle, such that selection primarily acted on carrying capacity, representing the maximum population density a culture can sustain. The recurrent insertion upstream of ZtIPO323_059140 therefore represents a candidate source of adaptive cis-regulatory variation, although its contribution to this phenotype remains to be established. Finally, we explored how LINE insertions might influence neighbouring gene expression, by searching active LINE sequences for transcription factor (TF) binding motifs. We identified three motifs significantly enriched within the first 100 bp of the 5ʹ end of the elements relative to other TE families and random genomic regions (Supplementary Table 10). All three corresponded to Zn(II)₂Cys₆ binuclear cluster DNA-binding proteins, a major family of fungal TFs^35–37^, indicating that LINE insertions could introduce binding sites for endogenous TFs into the regulatory regions of neighbouring genes.

Together, these results identify LINE insertions as a source of cis-regulatory variation, associated with increased expression of neighbouring genes and potentially providing new regulatory variants for selection to act upon.

### LINE activity supplies regulatory variation at adaptively relevant loci in natural populations

Our mitotic propagation experiment demonstrated the mutagenic capacity of the pilot-passengers LINE system under controlled conditions. To assess the contribution of these families to genome variation in natural populations, we analysed the four pilot-passengers LINE families using a genome-wide dataset of TE insertion polymorphisms across 1,570 *Z. tritici* genomes sampled worldwide^32^. Across natural populations, each family was represented by several hundred copies, placing them among the most abundant TE families in the species (Fig. 5a). Singleton insertions accounted for 19% to 25% of loci in these families, a fraction comparable to that of other abundant TE families of the species (Fig. 5a), indicating continued generation of new insertions.

**Figure 5.**
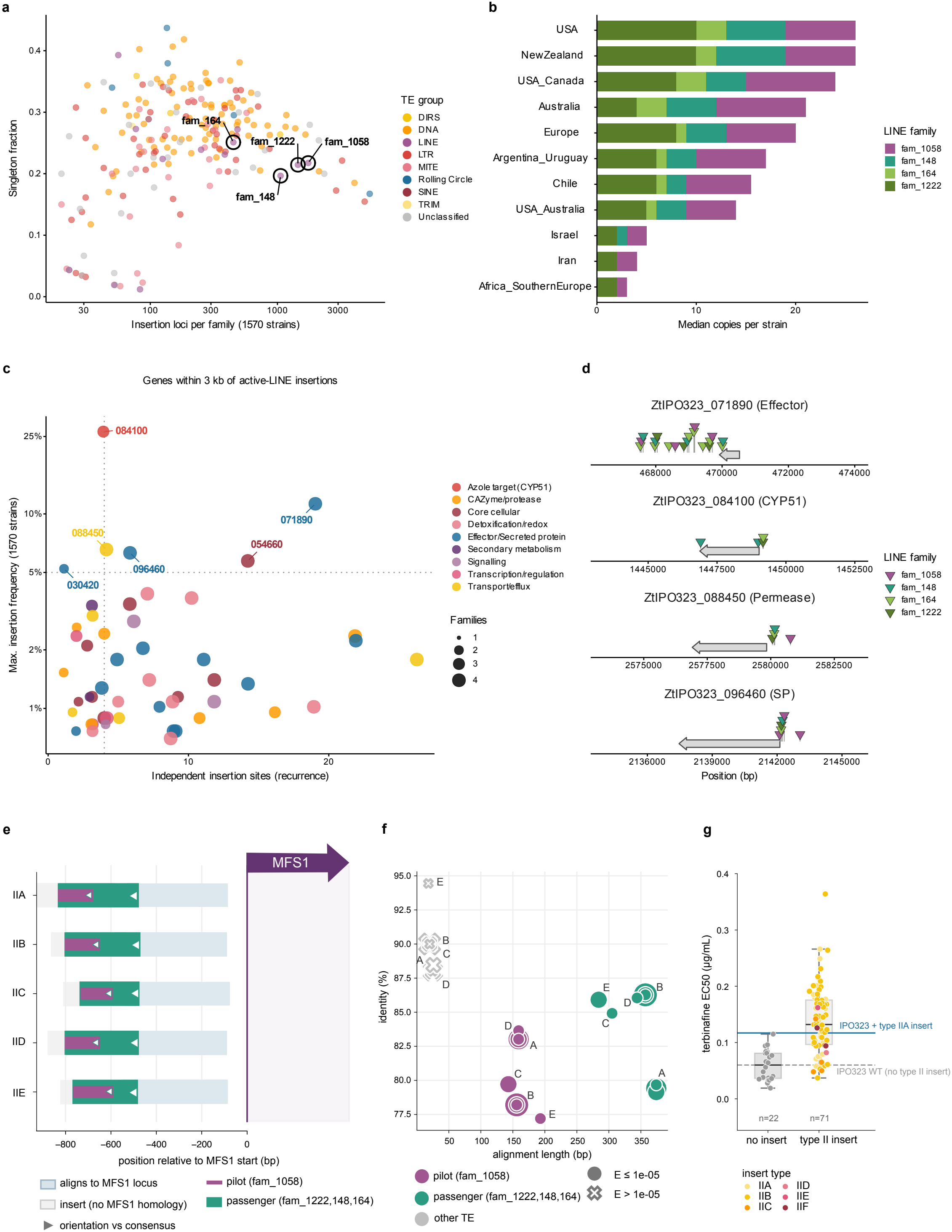
Transposable element dynamics of experimentally active LINE families in natural populations of *Zymoseptoria tritici*. **a)** Global dynamics of the most abundant TE families in *Z. tritici* populations. TE families with more than 20 copies were plotted as singleton fraction against copy number per family across the panel (log scale). Each point represents a TE family, coloured by order-level classification. The four active LINE families are circled and labelled. **b)** Median non-reference copy number per strain for the four active LINE families across population genetic clusters. Copy number increases from the Middle Eastern centre-of-origin clusters (Iran, Israel, Africa & Southern Europe) toward derived populations, mirroring the historical spread of the pathogen. **d)** *Z. tritici* genes within 3 kb of experimentally active LINE insertions. The y-axis represents the maximum insertion frequency across the panel (log scale) against the number of independent insertion sites (recurrence). Point size indicates the number of contributing families and colour the gene functional category. **g)** Locus maps of four candidate genes hit by experimentally active LINE insertions: a predicted effector (ZtIPO323_071890), the azole target CYP51 (ZtIPO323_084100), a permease (ZtIPO323_088450) and a secreted protein (ZtIPO323_096460). Grey arrows show gene models (arrowhead indicating gene strand). Inverted triangles mark individual insertions, coloured by family. **e)** *MFS1* promoter structure for each type II variant (P_MFS1_ ^type IIA^; P_MFS1_ ^type IIB^; P_MFS1_ ^type IIC^; P_MFS1_ ^type IID^; P_MFS1_ ^type IIE^) defined in Neau et al. (2026)^25^, one row per P_MFS1_ ^type II^ variant, oriented relative to the *MFS1* start codon (negative, upstream). Pale blue, amplicon sequence aligning to the IPO323 *MFS1* locus (no insert); light grey, the P_MFS1_ ^type II^ insert. Green bars are BLAST hits to the consensus sequences of the passenger families (fam_148, fam_164, fam_1222); purple overlay, hits to the pilot consensus (family_1058). Arrowheads give orientation relative to the family consensus. **f)** Best alignment of each P_MFS1_ ^type II^ sequence against pilot, passenger or other TEs sequences, with alignment length on the x axis, and identity on the y axis. P_MFS1_ ^type II^ amplicons sharing the same BLAST profile are presented as a single symbol; filled circles, E ≤ 1 × 10⁻⁵; crosses, E > 1 × 10⁻⁵; letters, P_MFS1_ ^type II^ variant. **g)** Terbinafine EC50 (µg mL⁻¹) for isolates without P_MFS1_ ^type II^ (n = 22) and with P_MFS1_ ^type II^ (n = 71), coloured by variant type. Boxes, median and interquartile range; whiskers, 1.5x IQR; grey band and dashed line, insert-free interquartile range and median; blue line, IPO323 carrying a P_MFS1_ ^type IIA^ insert. Mann-Whitney, p = 2.25 × 10⁻⁸.

We next examined how the abundance (i.e. copy number) of these families varied across the global distribution of *Z. tritici* populations. Copy number per genome differed among genetic clusters, with medians ranging from approximately 3 in Africa and Southern Europe to 26 in the USA (Fig. 5b). For each of the four families, isolates from North America, New Zealand and Australia carried more copies than expected, and isolates from populations closer to the centre of origin fewer (Supplementary Fig. 12a). This geographic pattern is consistent with the accumulation of insertions during the global expansion of *Z. tritici*^31,32^. Although demographic processes, including drift and variation in purifying selection, likely contribute to these differences, the substantial fraction of singleton loci is also consistent with recent or ongoing insertion activity of the pilot-passengers LINE families.

The genomic distribution of the LINE insertions identified from natural populations is consistent with the pattern observed during experimental mitotic propagation. The mean distance from an insertion to the nearest gene was ∼4 kb, compared with 2.15 kb expected under random genomic placement (*z* = 12.6, P = 0.001; Supplementary Fig. 12b). Likewise, the proportion of insertions within 3 kb of a gene was lower than expected under each of three null models including random genomic placement, size-matched resampling of other TE loci, and bootstrapping against other LINE families (P < 0.001; Supplementary Fig. 12c). Thus, the depletion of insertions near genes observed experimentally also occurred across natural populations, indicating a consistent bias in the genomic distribution of these LINE families. Nevertheless, a subset of insertions occurred in close proximity of genes. In total, 116 genes carried at least one insertion within less than 3kb distance, with up to 12 independent insertion sites per gene and contributions from as many as four LINE families (Fig. 5c). Among genes carrying recurrent insertions, the effector gene ZtIPO323_071890 was associated with 12 independent insertion sites, one of which reached a frequency of 10% across the population panel. In addition, the azole-resistance target CYP51 carried insertions at four sites, including one reaching a frequency of 25% (Fig. 5c,d). Although their regulatory consequences cannot be inferred from population distributions alone, the recurrence of insertions at these loci and the frequencies attained by some insertions show that gene-proximal insertions are retained in natural populations.

Finally, we found that the insertions previously described as LINE-derived elements in the promoter of the MFS1 efflux-pump transporter (P_MFS1_ ^type II^)^25^ are 5ʹ-truncated passenger copies (Fig. 5e). P_MFS1_ ^type II^ amplicons sequences from European field strains specifically matched the 3ʹ end of the passenger LINEs (280-375 bp, 85-86% identity), with no significant matches to other TE families (Fig. 5f). These insertions are associated with multidrug resistance (Fig. 5g)^24,25^, and a transcriptional fusion assay confirmed that the passenger-derived insertion alone increases MFS1 expression approximately ten-fold^38^. Passenger mobilisation therefore generated a cis-regulatory variant associated with fungicide resistance in the field, consistent with the insertion-mediated gene upregulation observed *in vitro*.

Together, these findings indicate that the activity characterised experimentally is sustained across natural populations. Although most insertions occur in gene-poor regions, the subset lying near genes can drive overexpression of key adaptive determinants. The pilot-passengers LINE families therefore constitute a persistent source of genomic variation in *Z. tritici*, with the potential to contribute to the evolution of adaptive traits.

## Discussion

This study provides evidence that TE mobilisation in a fungal genome represents a source of genomic, epigenomic and transcriptional variation, with potential consequences for rapid adaptation. Here, a single methylation-sensitive autonomous LINE mobilises multiple non-autonomous families, generating hundreds of new insertions and inducing genomic changes extending beyond the insertion site itself. Active LINEs introduce active chromatin islands into heterochromatic compartments and increase the expression of neighbouring genes when inserted upstream, while point mutations show no impact. The independent recurrence of an insertion upstream of a metabolic enzyme gene, together with its association with increased gene expression and higher *in vitro* growth carrying capacity, points to TE-mediated regulatory variation as a potential source of adaptive phenotypic variation. The extensive polymorphism of these same LINE families across natural populations, including at loci involved in pathogenicity and fungicide resistance, places this process into a broader context of pathogen evolution of important traits in agroecosystems.

TE mobilisation in hypomethylated lines proceeded from a single coding-competent LINE family that supplied the machinery for multiple non-autonomous families. Non-autonomous elements generally depend on autonomous elements from a different TE type or arise as internally deleted derivatives of autonomous elements. For example, SINEs exploit the machinery of LINEs in eel^39^ and humans^40^, while the recently described Hornet-Hormin system in *Fusarium oxysporum* involves a full-length hAT element mobilising MITEs during mitotic propagation^41^. Our system differs from these examples as the autonomous and non-autonomous families belong to the same LINE superfamily, yet the passengers are not deletion derivatives of the pilot. Instead, they share limited sequence similarity except for a shared 3’ tail, which often serves as a recognition signal for these elements^39,42–44^. LINEs differ in their RNA recognition specificity. Human L1, for example, can mobilise diverse cellular RNAs^42^, while other LINEs preferentially recognise their cognate 3’ ends^43^. In our system, mobilisation was restricted to families sharing the same 3’ sequence, consistent with sequence-specific recognition by the autonomous partner. Beyond this specificity, passenger mobilisation remains conditional on the pilot. Restoring 5mC suppressed transposition despite the continued availability of passenger transcripts, indicating that the methylation state of the pilot determines whether the system is active, independently of passenger transcript supply. Similar dependencies have been reported in other autonomous-non-autonomous systems, including human LINE-1/Alu^40,45^, rice Pong/mPing^46^, and *Arabidopsis thaliana* CACTA/Pack-CACTA elements^47^, in which inactivation of the autonomous element impedes the mobilisation of non-autonomous partners. Although we characterised this system in a single strain, the pilot-passengers LINEs show parallel dynamics across 1,570 natural isolates and belong to the group of TEs that have expanded recently in this species^32^. This supports the broader occurrence of this pilot-passengers system across natural populations. Establishing whether the system remains active in natural populations will require identifying intact pilot copies alongside evidence of ongoing mobilisation.

We show that the activity of this system is a source of cis-regulatory variation in the fungal genome. However, the regulatory consequences depend on the genomic distribution of new insertions. Insertions accumulated predominantly in TE-rich compartments, reducing the frequency of insertions in gene-rich regions. Preferential integration into gene-poor regions has been reported for several TE families^48,49^, however the distribution observed here may reflect purifying selection against insertions in gene-rich regions during serial transfers. Interestingly, the sequences flanking expressed copies insertions gained H3K27me3 within these compartments, indicating local chromatin states remodelling upon LINE activity. Although relocalisation of H3K27me3 was reported in *Z. tritici* following depletion of H3K9me3^50^, what triggers the local gain reported here remains to be established. Insertions in near genes were less frequent, yet they altered the expression of neighbouring genes in our system, with upstream insertions consistently increasing gene expression. Similar effects were reported in other eukaryotes, with upstream MITE insertions associating with higher expression of genes in *Caenorhabditis inopinata* relative to their *C. elegans* orthologues^51^, or *Alu* elements within 5’ UTRs modulating the translational efficiency of their host transcripts^52^. More broadly, TEs generally contribute promoters and transcription factor binding sites in plant genomes^53,54^ and in animals^55^. Here, we found that active LINEs carry motifs matching the binding sites of Zn(II)₂Cys₆ binuclear-cluster transcription factors, a fungal-specific family described as regulators of pathogenicity genes in *Magnaporthe oryzae*^56^ and *Parastagonospora nodorum*^35^ and contributes to growth, morphogenesis and virulence in *Z. tritici*^37^. An insertion carrying these motifs would therefore place the adjacent gene within reach of such regulators that control growth and infection. New copies also carried H3K4me2 and were depleted of H3K9me3, therefore introducing accessible chromatin at the landing site^57^. Chromatin accessibility alone may promote transcription of adjacent genes while also allowing transcription factors to bind the embedded motifs. Both mechanisms may contribute to the effects of new insertions on neighbouring gene expression. Such effects may arise at many insertion sites, but their recurrence across independent evolved lines points to insertions that may have conferred a selective advantage. The only recurrent insertion we recovered was located upstream of a short-chain dehydrogenase/reductase-like (SDR) gene and associated with its upregulation exclusively in hypomethylated evolved lines which achieved gains in carrying capacity. Given the role of SDR enzymes in carbonyl reduction^58^, increased expression may have enhanced the capacity to process carbonyl compounds accumulating during *in vitro* growth, therefore contributing to the improved carrying capacity. This illustrates the potential for these LINEs to generate regulatory variation with adaptive consequences. The MFS1 promoter insertions provide a particularly compelling proof-of-concept, as previously described type II inserts^24,25^ correspond to 5ʹ-truncated passenger elements that retain the 3ʹ end of the LINE and directly increase MFS1 expression^38^. Although 5ʹ truncation is a frequent outcome of LINE retrotransposition, the mechanisms underlying this process remain poorly understood^59^. Our findings reveal that truncated LINE derivatives can nevertheless retain functional sequences that modify host gene expression. In natural populations, insertions from these families also recur at the *CYP51* promoter. Although their direct effect on expression remains to be established, elevated expression of this gene is known to confer azole resistance^60^, suggesting additional candidates for passenger-mediated regulatory variation.

Transposition rates generally exceed point mutation rates across eukaryotes, yet show extreme variation within and between species^7^. Our results capture both within *Z. tritici*, revealing substantial variation in TE mobilisation among genetic backgrounds and a predominance of insertions over point mutations during mitotic propagation. In our experimental conditions, transposition occurred only in one strain, where the autonomous LINE retained intact coding sequences. Copies in the other strains carried premature stop codons, consistent with the activity of RIP^11^. The four strains used here represent only a limited sample of the TE diversity within *Z. tritici*^32,61^, and different genetic backgrounds may harbour distinct TE families with mobilisation potential, as suggested by the recent expansion of a LTR retrotransposon family in North American populations of *Z. tritici*^32^. Additionally, the absence of detectable mobilisation does not exclude activation of other elements under different conditions. Environmental stress can trigger TE activation, as illustrated by the heat-induced activation of ONSEN elements in *A. thaliana*^62,63^. In *Z. tritici*, nutrient starvation and host infection were shown to de-repress distinct TE families, suggesting that other elements could mobilise under such conditions^64^. Therefore, loss of 5mC in *Z. tritici* created a permissive state for transposition, but the extent to which this translates into TE mobilisation depends on multiple factors. In the lines where mobilisation occurred, insertions accounted for most of the genomic variation accumulated during mitotic propagation, a pattern also reported during experimental evolution of *F. oxysporum*, in which TE insertions outnumbered point mutations and drove plate adaptation^41^. In clonally propagating pathogens, TEs are described as major drivers of adaptive genome evolution^41,65,66^. In *Z. tritici*, TE-mediated variation may be particularly relevant during the asexual phase of the life cycle, when newly arising insertions could contribute to genetic variation potentially facilitating rapid adaptive shifts. We speculate that the widespread loss of 5mC in *Z. tritici* carried a limited fitness cost as other defense mechanisms continue to constrain TE activity and persistence^67,68^, while potentially increasing the contribution of TE mobilisation to genomic plasticity.

## Methods

### Fungal strains and culture conditions

We used the following four *Z. tritici* strains: IPO323 (Netherlands) and ST99CH_3D7 (Switzerland), which carry a non-functional *dim2* allele, and IR01_26b and IR01_48b (Iran), which carry a functional *dim2*^33^. The complementation IPO323::*dim2*_IR01_26b_ (+*dim2*) and IR01_26bΔ*dim2* were obtained from Möller et al. (2021)^33^. Strains were stored at −80 °C in 50% glycerol or on anhydrous silica gel. Pre-cultures were started from glycerol stocks in liquid YMS (4 g L⁻¹ yeast extract, 4 g L⁻¹ malt extract, 4 g L⁻¹ sucrose) or on YMA (YMS with 12 g L⁻¹ agar), both with 50 µg mL⁻¹ kanamycin. Liquid cultures were grown for 7 days at 18 °C and 180 rpm in the dark. Spores were harvested by filtering through two layers of sterile gauze and centrifuging (3,000 × g, 10 min), or by scraping plates, and resuspended in sterile water. Spore concentrations were counted on KOVA® GLASSTIC® slides from images, using the Spore Counting v.9 ImageJ macro (https://github.com/jalassim/SporeCounter).

### Generation of *dim2* deletion and complementation lines

We generated a complementation line in ST99CH_3D7 (ST99CH_3D7::*dim2*_IR01_26b_) and a deletion line in IR01_48b (IR01_48bΔ*dim2*). For the complementation, *dim2*_IR01_26b_ with its native regulatory regions and a hygromycin cassette were flanked by ∼1-kb homology arms of the ST99CH_3D7 *dim2* locus, so that the resident allele is replaced. For the deletion, ∼1-kb flanks of *dim2* from IR01_48b were joined to a hygromycin resistance cassette (from pES6), so that the cassette replaces the *dim2* coding sequence. Plasmids were verified by whole-plasmid Oxford Nanopore sequencing (Microsynth) and transformed into *Z. tritici* via *Agrobacterium tumefaciens* AGL1 as described by Alassimone et al. (2024)^69^(Supplementary Note 1). Integration at the target locus was confirmed by long-read amplicon sequencing, and single-copy insertion by quantitative PCR^69^(Supplementary Note S1). Primers and plasmid maps generated for this study are available in Supplementary Table 11 and at 10.5281/zenodo.24835460), respectively. Global 5mC was measured in all parental lines with the 5-mC DNA ELISA Kit (Zymo Research, D5325) on 100 ng of genomic DNA per well extracted using QIAGEN Plant Mini Kit (QIAGEN) as described in Lorrain et al. (2026)^70^. The detailed procedure is described in Supplementary Note 1.

### Experimental evolution

For each strain, pairs of *+dim2*/*-dim2* were pre-cultured from glycerol stocks (100 µL) in 50 mL glucose-peptone medium (GPL: 14.3 g L⁻¹ dextrose, 7.1 g L⁻¹ Bacto peptone, 1.4 g L⁻¹ yeast extract, 50 µg mL⁻¹ kanamycin) for 5-7 d at 18 °C and 120 rpm. Three replicate populations per line were founded at 2.5 × 10⁵ spores mL⁻¹ in 25 mL GPL in 50-mL tubes closed with micropore tape and grown for 7 d at 18 °C and 120 rpm. Every 7 days, 1 mL of each population was transferred into 24 mL of fresh GPL (1:25 dilution). In total, 25 serial transfers were performed. At the end of the 25th transfer, spores were collected and regrown for one additional cycle to obtain sufficient material for DNA extraction, RNAseq and ChIPseq. Including the initial culture, the sequenced populations therefore experienced 27 growth cycles. Growth of all ancestors in the same medium and at the same starting density confirmed that 7 days was sufficient for every line to reach stationary phase so that no population was diluted out and the effective population size remained large enough for selection to dominate drift (Supplementary Note 2). Three single colonies per IPO323 and IR01_26b evolved population were isolated on YMA and re-inoculated in YMS and stored as glycerol stocks.

### PacBio HiFi sequencing, reference assemblies and read alignment

High-molecular-weight DNA was extracted with a CTAB protocol from Fagundes et al. (2020)^71^. Library preparation and sequencing with PacBio HiFi were performed by BMKGene (Biomarker Technologies, Münster, Germany)(Supplementary Table 12).

We assembled *de novo* genomes of each wild-type parental strain to account for differences to the published reference genomes. Additionally, we performed *de novo* genome assemblies for the two post-evolved IPO323 single colonies used for ChIP-seq and RNA-seq (WT 18 °C R3 SC2 and +*dim2* 18 °C R2 SC1). HiFi reads were assembled with hifiasm v0.25.0^72^, and primary contigs were scaffolded with RagTag v2.1.0^73^ against the published assembly of each strain^74^. Genomes of evolved single colonies were scaffolded against the wild-type parent. Unplaced and mitochondrial contigs were removed (Supplementary Table 13). Genes annotations^74,75^ were transferred to *de novo* assemblies with Liftoff v1.6.3^76^, and TEs were annotated with Earl Grey v7.4.0^77^ using the curated library ZymTri_2023 v1.0^34^. Simple repeats, low-complexity regions, satellites and RNA genes were excluded from all TE analyses. All lines of a strain were aligned to its WT-ancestor assembly with pbmm2 v26.2.99 (HiFi preset; https://github.com/PacificBiosciences/pbmm2).

### Cytosine DNA methylation profiling

CpG methylation was estimated from polymerase kinetics in PacBio circular consensus reads with pb-CpG-tools v3.0.0 (aligned_bam_to_cpg_scores; model-based pileup, both strands combined; https://github.com/PacificBiosciences/pb-cpg-tools) at the CpG sites of the wild-type parent assembly, so that all lines of a strain were scored at the same sites^78^. 5mC of a genomic feature (CDS, TE copy, intergenic region) was assessed as the average over its CpG sites, for features with ≥ 5 CpGs with data in both genotypes. Genome-wide and TE-loci 5mC means were calculated over all nuclear CpG sites and over CpG sites inside TE loci respectively, and compared between +*dim2* and -*dim2* by a paired *t*-test with the four strains as replicates. A TE copy was considered Dim2-responsive if its methylation was > 10 percentage points higher in the +*dim2* genotype. The contribution of TE classification and copy length to the per-copy change was estimated with a linear mixed model fitted by REML (Δ ∼ isolate + class + (1 | family) + (1 | family:isolate)). The model was fitted twice, with and without copy length as a fixed effect. Variance components were expressed as shares of the total, with the fixed-effect contribution taken as the variance of the fitted values of each term and the class term split into an order component and the remainder 95% confidence intervals were obtained from 200 bootstrap refits resampling families with replacement.

### Structural variants and TE insertions

SV signatures were collected per sample with pbsv discover v2.11.0 (--hifi), and SVs ≥ 50 bp were called with pbsv call (--hifi), per sample and jointly for all samples of a strain^79^. We considered a joint call (FILTER = PASS) as a new variant in an evolved sample if the sample carried the alternative allele and the parent of the same genotype was genotyped as reference with no reads supporting the alternative allele and at least 5 reads at the site. New TE insertions were detected with two read-based callers: (i) pbsv insertions and deletions of 200-20,000 bp were aligned to the TE library with minimap2^80^ (asm20, up to 5 alignments, no secondary alignments) and assigned to the best-matching family at ≥ 70% identity over ≥ 80% of the SV sequence; (ii) TrEMOLO^81^ (modified fork github.com/iglavincheska/TrEMOLO, commit f23eeb0) was run in OUTSIDER mode on the same reads, against the same WT-ancestor assembly and TE library reference (families assigned by BLAST at ≥ 80% identity over ≥ 80% of the TE length) (Supplementary Note 3). Calls of the two callers within 10 bp of each other in the same line were considered the same event. Calls were removed if the parent of the same genotype, processed identically, had a TE call of the same family within 10 bp. Calls supported by ≤ 2 unclipped reads or by ≤ 5% of the reads in population or ≤ 50% in single colonies were removed. Calls from the population and the single colonies of the same replicate were treated as one insertion when they were within ≤ 10 bp. Calls from different replicates were always kept as separate events.

### SNP calling

SNPs were called in each evolved sample against the parent of the same genotype (WT ancestor for WT lines; +*dim2* or Δ*dim2* parent for *dim2* lines). Reads from a copy absent from the reference (e.g. a new TE insertion or a duplication), or reads extending into an SV that can lead to false SNPs, were placed on the most similar reference sequence where their differences appear as SNPs. Therefore, only primary, unsplit alignments with MAPQ ≥ 20, ≤ 50 bp clipped and an edit distance ≤ 1% of the aligned length were used (1-6% of reads removed). Candidate SNPs were called with GATK Mutect2 v4.6.1.0^82^ (evolved sample as tumour, parent as normal) and filtered with the FilterMutectCalls function. The benchmarking of SNP calling is described in Supplementary Note 4. Single-base substitutions with FILTER = PASS were kept if they had ≥ 4 alternative reads, a depth of >15 reads in both the sample and the parent, and an alternative-allele frequency ≥ 0.10 in populations or ≥ 0.80 in single colonies (read counts from bcftools mpileup v1.22^83^). Based on the depth obtained (31-62x) the lowest detectable frequency in populations was 0.10-0.13. Substitution classes, sequence contexts and TE overlap were compared with the genomic expectation by two-sided binomial tests.

### Structure of the new insertions and autonomous family_1058 copies

For the new insertions of IPO323 WT, the inserted sequence was taken from the pbsv allele or, for TrEMOLO-only calls, from the TrEMOLO output. Each insertion was aligned to the consensus sequence of its family with blastn using BLAST+ v2.16.0^84^. Completeness was calculated as the proportion of the consensus length covered by the alignment. Insertions covering ≥ 95% of the consensus were classified as full length, and the remaining insertions as truncated. New insertions were put in sense orientation and compared all-against-all to calculate d = 1 - (identity x coverage), with coverage taken as the aligned length divided by the length of the shorter sequence. Sequence groups were defined as clusters joined at d ≤ 0.05, that is identity x coverage > 0.95 (Supplementary Note 5). A consensus was built for each group (MAFFT --auto^85^) by majority base per column, keeping columns where ≥50% of the members spanning them had a base. To identify parental source copy, group consensus sequences were searched against the WT-ancestor assembly (megaBLAST^86^, *E* ≤ 1 x 10^-10^) and loci with ≤ 99% identity and ≥ 95% of the query were counted and annotated.

All six frames of every insertion were translated between stop codons and searched for RT (Pfam RVT_1, PF00078) and EN (Pfam Exo_endo_phos_2, PF14529) domains with hmmsearch^87^ (*E* ≤ 1 x 10^-5^). Shared 3ʹ ends with the transposed family_1058 copy were identified by blastn^84^ (*E* ≤ 1 x 10^-5^), and tested for specificity against the WT-ancestor genome (hits ≥ 50 bp). Candidate autonomous family_1058 copies were defined by 1) RT and EN in one sense ORF; 2) an upstream ORF1; and 3) no premature stop codons in either ORF relative to the active TEs in IPO323 WT. The classification was applied to the four WT strains. Each group consensus was aligned to the curated TE library (blastn^84^, E ≤ 1 × 10^-5^, HSPs ≥ 50 bp, best HSP per library family retained) and the families ranked by bitscore, to test whether any element outside the four transposing LINE families matched better.

### RNA-seq

The IPO323 WT and +*dim2* parents and the evolved single colonies WT 18 °C R3 SC2 and +*dim2* 18 °C R2 SC1 were grown in triplicate in GPL at 18 °C for 4 d from 2.5 × 10⁵ spores mL⁻¹, and 2 mL of culture was pelleted (9,400 × g, 2 min) and flash-frozen as described in Miñana-Posada et al. (2025)^88^. RNA extraction, poly(A) enrichment, strand-specific library preparation and paired-end 150-bp sequencing (Illumina NovaSeq X) were performed by BMKGene (Biomarker Technologies, Münster, Germany)(10.1-11.8 million read pairs per sample). Reads were trimmed with Trimmomatic v0.39^89^ and mapped to the IPO323 WT-ancestor assembly with STAR v2.7.10b^90^ in two-pass mode, keeping multimapping reads for up to 100 loci (96.1-98.3% of pairs mapped uniquely)(Supplementary Fig. 13; Supplementary Table 14; details in Supplementary Note 6). Genes and individual TE copies were quantified with TElocal v1.1.3 (multi mode), and TE families with TEcount (TEtranscripts v2.2.4)^91^. Transcription of a TE copy or gene was considered detected at ≥ 1 CPM in ≥ 2 of 3 replicates. Differential expression was tested with DESeq2^92^ after removing features with < 10 reads in total, with log₂ fold changes shrunk with ashr^93^ and gene/TE with adjusted P < 0.05 were called differentially expressed. For the comparison of the same target genes between the two evolved lines, shrunken log₂ fold changes were standardised within each contrast as a robust z, (log₂FC - median)/(1.4826 x MAD), over the genes passing the expression filter in that contrast. Expressed passenger copies (≥ 1 CPM) were split by their methylation response in +dim2, into copies gaining 5mC (Δ5mC ≥ + 10 percentage points) and copies without a gain. Details are given in Supplementary Note 6.

### ChIP-seq

ChIP was performed as described in Möller et al. (2023)^94^ on the IPO323 WT and +*dim2* parents and the colonies WT R3_SC2 and +*dim2* R2_SC1, grown on YMS agar for 3-4 days at 18 °C, for three biological replicates. Chromatin was crosslinked with 0.5% formaldehyde for 15 min, digested with micrococcal nuclease (NEB, #M0247S) and immunoprecipitated with 3 µL of anti-H3K4me2 (ActiveMotif, 39141), anti-H3K9me3 (ActiveMotif, 39062) or anti-H3K27me3 (ActiveMotif, 39155) and Dynabeads Protein A, in three biological replicates per line and mark, with one input per line. Libraries were sequenced by BMKGene (Illumina NovaSeq X, 2 × 150 bp; Biomarker Technologies, Münster, Germany). Reads were trimmed (Trimmomatic v0.39)^89^, aligned with Bowtie2 v2.5.1^95^ (--no-mixed --no-discordant) to the IPO323 WT-ancestor assembly as well as their own assembly, and deduplicated (Picard v2.26.2^96^)(Supplementary Table 15; Supplementary Fig. 14). Uniquely mapped pairs (both mates MAPQ ≥ 30) were used for all analyses except TE-body signal, for which all mapped pairs were used as well, because young near-identical copies are not uniquely mappable. Coverage was normalised to 1× (deepTools v3.5.5^97^), and log₂(ChIP/input) tracks were computed against the input of the same line (pseudocount 0.05) and averaged over replicates. Peaks were called with MACS2 v2.2.9.1^98^ (narrow for H3K4me2, broad for H3K9me3 and H3K27me3), and consensus peaks were regions called in ≥ 2 of 3 replicates. For comparison between lines, each track was expressed as a genome *z*-score and positions with low input coverage were excluded. Old passenger copies (families 148, 164 and 1222) were compared with matched other TE copies (Supplementary Note 6). Peak coverage of TE bodies was compared between groups within a line by compartment-stratified tests and between parent and evolved line by paired Wilcoxon tests on matched copies. Chromatin flanking new insertions, old passenger copies, matched TEs and 1,000 random TE junctions was summarised over the flanks in 500-bp windows. Because the change after evolution depends on the starting level, the evolved level was modelled by ANCOVA (evolved ∼ parent + group) against random junctions and against matched TEs, and the same sites were analysed in the +dim2 line, which carries none of the new insertions, as a control. Details are given in Supplementary Note 7.

### Insertion sites and expression of neighbouring genes

Overlap of the new IPO323 WT insertion sites with TEs, genes, intergenic regions and the consensus peaks of the WT parent was tested with regioneR^99^ permutations (10,000 randomisations, placed uniformly over the genome or over TE bp) (Supplementary Note 8). Genes with a new insertion (WT R3_SC2) or a new SNP (+*dim2* R2_SC1) inside them or within 5 kb were classified by position, and their log₂FC (evolved vs own parent) was compared with matched control genes (same compartment, similar parental expression and flanking TE content, no new variant within 5 kb) by resampling, by site permutation and with the same genes in the other line which lacks these sites (Supplementary Note 9). Known transcription-factor motifs in the new insertions and the old passenger copies were scanned with FIMO and tested for enrichment with SEA (MEME suite, JASPAR 2024 CORE fungi non-redundant)^100^ (Supplementary Note 10).

### In vitro and in planta phenotyping

Growth was measured in 96-well plates at a final density of 2.5 × 10⁵ spores mL⁻¹ in GPL (18 °C), GPL with 1 M KCl or 1 mM H₂O₂ (18 °C), or GPL at 28 °C, with four technical replicates per line; OD₄₀₅ was read at 12 time points over 144 h. OD was converted to spore density with a per-line calibration series, and the area under the growth curve (eAUC) of each evolved line was divided by the median eAUC of its ancestor in the same condition and batch. Carrying capacity and doubling time were obtained from the logistic fit described in Supplementary Note 2. Sensitivity to bixafen and propiconazole was measured in 10-fold dilution series after 96 h, changes are given as the ratio of evolved to ancestral EC₅₀. For virulence, second leaves of wheat cv. Drifter (17 days after sowing) were spray-inoculated with 1 × 10⁷ spores mL⁻¹ in 0.1% Tween 20, kept at 100% humidity for 3 d, and collected at 21 d post-inoculation; necrotic leaf area and pycnidia density were quantified with SeptoSympto^101^ (Supplementary Note 11). Evolved lines were compared with their ancestor by one sample t-tests of the log2 ratio against zero, and corrected by Benjamini-Hochberg.

### TE insertion polymorphism in natural populations and detection of *dim2* in draft genomes

We used the TE insertion dataset from Baril et al. (2025)^32^ generated using the McClintock2 pipeline^102^, and a curated library of 331 TE families^34^ for 1,953 *Z. tritici* genomes generated with short-read sequencing. We restricted our analyses to the 1,570 isolates with an unambiguous genetic cluster (11 clusters; Supplementary Table 16)^32^. For each TE family, we counted reference and non-reference insertion loci, the number of loci per isolate and insertion frequencies, and compared the site-frequency spectrum and singleton fraction of the four LINE families active in our experiment (1058, 148, 164 and 1222) with those of all families with ≥ 20 non-reference loci. Proximity to genes (≤ 3 kb) and to gene categories (effectors, transporters, transcription factors, detoxification and secondary-metabolism genes, CYP51) was compared with random placement using regioneR package^99^, with other TE loci and with other LINE families, using family-level Wilcoxon tests (Supplementary Note 12).

We assembled draft genomes for the 1,570 isolates with SPAdes v4.3.0^103^. We detected *dim2* as described in Feurtey et al. (2023)^31^. We used the IR01_26b *dim2* and its two flanking genes (Zt10_006_0416; Zt10_006_0417_dim2; Zt10_006_0418)^31^ as queries in a blastn search (BLAST+ v2.16.084, default parameters). We counted a *dim2* hit as the native copy when at least one flanking gene aligned to the same scaffold. Copies with ≥ 99% identity were classified as reference-like. Population metadata and dim2 status are gathered in Supplementary Table 16.

### MFS1 promoter insert characterisation

The *MFS1* locus (ZtIPO323_079140) was extracted from the IPO323 parental assembly plus 2,000 bp of upstream sequence. Amplicon consensus sequences of *MFS1* promoter regions from European field strains with type II inserts (n = 83) characterized in Neau et al. (2026)^25^(Supplementary Note 13) were compared with blastn search (BLAST+ v2.16.0^84^, default parameters) the curated *Z. tritici* TE consensus library (ZymTri_2023.manCurTE.v1_0)^34^. Hits were assigned to three categories: the autonomous LINE family_1058, the non-autonomous families family_148, family_164 and family_1222, and all other TE families. For each amplicon the highest-scoring alignment in each category was retained, with alignments at E ≤ 1 × 10⁻⁵ treated as significant and weaker alignments retained but flagged, so that the “other families” category functions as a within-amplicon negative control rather than being silently dropped. Terbinafine EC50 values collected from Neau et al., (2026)^25^ were compared between field isolates carrying no promoter insert (n = 22) and those carrying any type II insert (n = 71) using a two-sided Mann-Whitney *U* test (reference strains excluded).

## Data availability

The sequencing data generated in this study including PacBio HiFi, RNA-seq and ChIP-seq reads are publicly available from the NCBI Sequence Read Archive and NCBI Gene Expression Omnibus (GEO), with accession IDs: PRJNA1573063 for PacBio HiFi reads, GSE358163 for RNA-seq and GSE358293 for ChIP-Seq. The source data for TE dynamics in *Z. tritici* populations^32^ are available at: https://zenodo.org/records/17189961. The MSF1 promoter amplicon sequencing data are available at data.gouv.fr under the DOI: https://doi.org/10.57745/NGQAXE. *De novo* assemblies, and TE annotations of the parental and post-evolved lines and plasmid maps are available at the Zenodo repository: 10.5281/zenodo.24835460.

## Code availability

All custom scripts generated for data analyses and visualization are available at https://github.com/iglavincheska/allAboard_LINEs. The source data used for generating figures are available at the Zenodo repository: 10.5281/zenodo.24835460.

## Authors contributions

CL conceived and supervised the study. IG and CL designed the experiments. IG and CL performed data acquisition. EN contributed to generating the MFS1 promoter amplicon sequence data. IG and CL performed the data analysis and interpretation, with input from EN on the MFS1 promoter locus. IG and CL wrote the manuscript, and all authors revised and approved the final version.

## Assistance from an AI language model

AI was used to provide recommendations to improve grammar and clarity based on input from the authors. All suggestions were carefully reviewed and edited by the authors to ensure the final text accurately conveyed the intended message.

## Acknowledgements

We thank Prof. Bruce McDonald for hosting this research in the Plant Pathology group at ETH Zurich. We thank the research assistant of the Plant Pathology group, Lina Jäger for her contribution in conducting the evolution experiment. We thank Prof. Eva Stukenbrock for providing two of the strains used in this study. We are also grateful to Dr. Sabine Fillinger and Dr. Simon Patry-Leclaire for sharing their functional analyses of the MFS1 promoter insertions. DNA extraction for long-read sequencing and growth phenotyping were performed in collaboration with the Genetic Diversity Centre (GDC), ETH Zurich. This work was supported by a Swiss National Science Foundation Ambizione grant (PZ00P3_209022).

## Figure Legends

**Supplementary Figure 1. Dim2-dependent CpG methylation in the isogenic parental strains. a)** Change in CpG methylation by genomic context. Shows the methylation difference (mutant - WT, percentage points) per feature in coding sequence (CDS), transposable elements (TE) and intergenic regions for each isogenic pair. Contexts are mutually exclusive and assigned in priority CDS > TE > intergenic. Feature methylation is the mean over CpG sites with data, and only features with ≥5 CpG sites in both genotypes are included (n[CDS] 25,027-25,649; n[TE] 4,204-4,816; n[intergenic] 18,316-18,877). Points show a random subset of at most 3,000 individual features per strain and context. **b)** Sources of variation in the Dim2-dependent methylation change among TE copies. The plot shows the share of variance in per-copy Δ (+dim2 - -dim2) CpG methylation explained by each component of a linear mixed model fitted by REML. “Classification” is the sum of order, class and family. Points show estimates and lines 95% CIs from 200 bootstrap resamples of families. **c)** Dim2-dependent methylation by TE copy length in each isogenic pair. Bars show the number of TE copies per 100-bp length bin (copies >3 kb pooled), divided into copies affected by Dim2 (methylation gain >10 percentage points with functional dim2; blue) and unaffected copies (grey). The plotted line shows the percentage of affected copies per bin, with 95% Wilson CIs, for bins with ≥20 copies. The dashed line marks 50% of copies at a given length bracket. All TE copies with ≥5 CpG sites in both genotypes are included. **d)** Per-copy methylation change across TE families. The heatmap shows Δ (mutant - WT, percentage points) CpG methylation for every copy of the families from the shared *Z. tritici* TE library with ≥20 copies in at least one strain. There is one row block per strain, and columns are families grouped by order and sorted by median copy length (short to long). Within each family, copies are sorted from the largest to the smallest Dim2-dependent gain. The colour scale is clipped at ±75 points, and grey marks families with no copy in that strain. The top track shows the median copy length per family with its interquartile range (log scale).

**Supplementary Figure 2. New point mutations in the evolved lines. a)** Number of new SNPs per population against mean nuclear sequencing depth of the reads used for SNP calling (log scale). Colour shows dim2 status (blue, -dim2; yellow, +dim2) and marker shape the genetic background (circle, IPO323; square, ST99CH_3D7; triangle, IR01_26b; diamond, IR01_48b). **b)** Substitution classes of the new SNPs per population: C>T/G>A transitions, T>C/A>G transitions and transversions, as proportions of all new SNPs in that population; numbers above the bars are the total SNPs. Populations with fewer than 10 SNPs are shown in transparent colors and are excluded from panel c). **c)** Sequence context of C>T/G>A transitions per population: the 3ʹ base (CpA, CpC, CpG, CpT), the trinucleotide context (5ʹ-NCN-3ʹ), and the percentage of C>T/G>A transitions inside annotated TEs beside its expected value. Heatmap gives the percentage of C>T/G>A transitions. Only populations with ≥10 C>T/G>A transitions are shown. The expected value is the share of all genomic C and G bases that lie inside a TE, so it is the percentage expected if C>T/G>A mutations arose at C/G sites independently of TE annotation.

**Supplementary Figure 3. Methylation, sequencing depth and TE insertions in the evolved lines. a)** Genome-wide CpG methylation of parents and evolved populations. Per line, the open diamond marks the parent, dots the replicate populations and the bar their mean. Colour shows dim2 status (blue, -dim2; yellow, +dim2). **b)** Novel TE insertions per population (pbsv TE insertions/duplications plus TrEMOLO-only insertions) against mean nuclear sequencing depth. Colour shows dim2 status; marker shape shows strain (circle, IPO323; square, ST99CH_3D7; triangle, IR01_26b; diamond, IR01_48b). **c)** Population frequency of novel TE gains, one panel per line with the replicates pooled, in 12 equal log-width bins from 1 to 100% (log y axis). Bars are stacked by caller: pbsv + TrEMOLO (dark red), pbsv only (pink), TrEMOLO only (green). *Dashed line:* the 5% frequency cut-off for insertions considered in the study. **d)** Novel TE calls by caller for the populations, and where sequenced, the single colony of the same replicate (SC) filtered by frequency (>5% in population; >50% in single colonies). Solid bars are TE gains (insertions/duplications); hatched bars are TE losses (deletions); numbers are all TE calls.

**Supplementary Figure 4. Sequence groups of the new IPO323 WT insertions. a)** Insertions per sequence group, largest group first and singletons pooled last, stacked by the TE-family annotation of the insertions; line (right axis) = cumulative percentage of all insertions. **b)** Insertions of each group per replicate; dot area ∼ insertions, with an insertion found in more than one replicate counted in each. **c)** Longest ATG-initiated ORF per insertion (dots) with the median per group (bar); the dashed line is ORF2 of the transposed fam_1058 copy (1,081 aa). **d)** Fraction of each group’s insertions whose longest ORF carries an RT (RVT_1) or EN (ERT) domain (hmmsearch, gathering cut-off). **b-d** share the group rows and their order with a. **e)** Parental copies matching each group consensus: rows = groups, columns = copies in the IPO323 WT parent with a >= 99% identical match covering >= 80% of the consensus. Dot colour = identity, dot area = fraction of the consensus covered; column label = its Earl Grey annotation; a red outline marks a parental copy annotated as a family that none of the group’s insertions carries. **f)** Genome-wide loci in the parent with a blastn hit of the shared 3’ tails, the fam_1058 3’ tails and the matching part of every group consensus, merged into unique loci (>= 50 bp aligned, E <= 1e-5).

**Supplementary Figure 5. The transposed fam_1058 LINE of IPO323 compared with most intact fam_1058 copies in ST99CH_3D7, IR01_26b and IR01_48b.** The mobilized fam_1058 element from the IPO323 WT parent is shown at the top as the reference. Its annotation gives the two open reading frames, ORF1 and ORF2, with initiation codons marked by triangles and stop codons by vertical bars. Below each, are a full-length fam_1058 copy of ST99CH_3D7 and the most intact copies from IR01_26b and IR01_48b, drawn in reference coordinates. For each aligned copy, the upper lane marks every difference from the reference: substitutions are colored by class as synonymous, non-synonymous, premature stop or non-coding. Substitutions consistent with Repeat-induced point mutations (RIP) (C>T in a CpA context, or G>A in TpG on the opposite strand) carry a dot above the lane. Indels are shown as triangles below the lane, pointing down for deletions and up for insertions relative to the reference. The lower lane shows each copy’s own coding potential rather than the reference’s: open reading frames of at least 100 codons on the sense strand, reverse transcriptase and endonuclease domain hits, and the copy’s own start and stop codons. The right-hand panel reports, per copy, overall nucleotide identity to the reference and the proportion of substitutions that are RIP-like.

**Supplementary Figure 6. Quantifying pilot and passenger copies, and their expression and methylation in the IPO323 parents. a)** Mappability of every TE copy: percentage of its 150-mers that occur exactly once in the IPO323 WT-parent assembly. Box = median and interquartile range, dots = copies; copies expressed in WT (>= 1 CPM in >= 2 of 3 replicates) are in the group colour and the rest are in grey. Pilot n = 179, median 86%; passenger n = 307, median 99%; other TEs n = 5,598, median 100%. Open diamonds are the five copies with an intact ORF1 and ORF2. **b)** Number of pilot and passenger copies with unique and multimapped RNAseq reads. Open bar = all copies of the group; shaded light to dark = the maximum set (all alignments, multimapping reads distributed), the minimum set (uniquely mapped reads only) and the >= 1 CPM set used throughout the analysis. **c)** Expression of the 9,791 expressed genes (>= 1 CPM in >= 2 of 3 replicates in either genotype; TPM, log scale, mean of 3 replicates) in IPO323 WT (top) and +dim2 (bottom), median 17 TPM. Markers: the family-level TPM of the pilot and of the passengers (triangle; sum over the copies of the group, which does not depend on how multimapping reads are split) and that total divided by the copies expressed in WT (circle). **d)** CpG methylation per copy in WT and +dim2 for every pilot and passenger copy >= 500 bp with methylation data and for the length- and CpG-matched other-TE control. Lines join the same copy; copies detected as expressed are drawn in the group colour, the rest in grey. Box = median and interquartile range; two-sided paired Wilcoxon signed-rank per group compare 5mC levels in WT and +dim2 (pilot *n* = 158, median change +43.1 points, P = 1.1e-27; passengers *n* = 230, +46.2, P = 3.1e-34; matched other TEs *n* = 388, +49.5, P = 1.6e-64).

**Supplementary Figure 7. Location preference of accumulated new TE insertions in IPO323 wild type (WT).** New TE insertions of IPO323 WT are compared with 10,000 random placements (i) uniformly over the genome (“genome”) and (ii) uniformly over TE sequence only (“TE”). **a)** Insertions per chromosome: observed (bars) and expected from the genome (gray) and TE (blue) permutations (diamond, mean; line, 2.5-97.5 %). Chromosomes where the observed count falls outside the permuted distribution are marked (two-sided binomial test, Benjamini-Hochberg correction; * *P* < 0.05, ** < 0.01, *** < 0.001). In the histograms (**b-i**) bars are permuted values, with a fitted normal curve; dashed lines are permutation mean; the green line is the observed value and z-score and raw permutation *P* are annotated above each panel. **b-c)** Insertions on accessory chromosomes (chromosomes 14-21), with placement over the genome (**b**) and over TE sequence (**c**). **d-f)** Insertions in TEs (**d**), genes (**e**) and intergenic sequence (**f**), placement over the genome. **G-i)** Insertions in H3K4me2 (**g**), H3K9me3 (**h**) and H3K27me3 (**i**) peaks, placement over the genome and over TE sequence. **j)** TE class of the copy at the insertion site: observed and expected for placement over TE sequence. **k)** TE families hit, relative to each family’s share of TE sequence (two-sided binomial test, Benjamini-Hochberg correction over the families; * *P* < 0.05, ** < 0.01, *** < 0.001). **l)** Kimura-2P divergence of the copy at the insertion site compared with random positions within TEs (two-sided Wilcoxon rank-sum).

**Supplementary Figure 8. Mappability and chromatin of new and pre-existing passenger copies**. **a)** Mappability of new and existing passenger copies. The percentage of the read pairs on each copy that map uniquely (MAPQ ≥ 30), pooling the ChIP libraries (three marks x three replicates) and the input of that line, for all four lines on their own assemblies. Box = median and interquartile range, points = copies. **b)** Peak coverage of the TE bodies. The percentage of body base pairs inside consensus peaks, each line on its own assembly. Rows = WT and +dim2, columns = marks; per group the parent is light and the evolved line dark; bars - mean ± s.e.m. Above the bars are the Benjamini-Hochberg adjusted *P* of the paired Wilcoxon test (evolved versus parent) and under it the *P* of this change compared with the matched other TEs (two-sided Mann-Whitney *U;* (Δ(evolved - parent) other TEs %) versus (Δ(evolved - parent) passenger group %)). **c)** Change of TE-body enrichment during evolution relative to other matched TEs. ANCOVA of the body genome z in the evolved line on the parental value plus copy group, with the matched other TEs as reference, computed on the same copies in WT (parent → WT R3 SC2) and +dim2 (parent → +dim2 R2 SC1). Points are the adjusted difference from the matched other TEs ± 95% CI. The right-hand column gives the WT - +dim2 contrast from the subgroup x genotype term of a single model fitted over both genotypes (after ∼ before x genotype + subgroup x genotype). Asterisks are two-sided *t*-tests on the respective coefficients, Benjamini-Hochberg adjusted across all marks, genotypes and subgroups within each model; * *P* < 0.05, ** < 0.01, *** < 0.001.

**Supplementary Fig. 9. Chromatin change in the flanks of new and pre-existing passenger copies. a)** Change of passenger flank enrichment relative to other matched TEs. Flank level in the evolved line regressed on the parental level plus copy group, with the matched other-TE edges as reference, in WT (blue) and +dim2 (yellow). Points are adjusted difference from the matched edges ± 95 % CI, for the 0.25-2.5 kb (circles) and 2.5-5 kb (triangles) flanks. The right-hand column gives the WT - +dim2 contrast from the subgroup x genotype term of a single model fitted over both genotypes (after ∼ before x genotype + subgroup x genotype). Asterisks are two-sided *t*-tests on the respective coefficients, Benjamini-Hochberg adjusted across all marks, genotypes and subgroups within each model; * *P* < 0.05, ** < 0.01, *** < 0.001. **b)** Peak coverage of the flanks. The percentage of the 0.25-5 kb flank base pairs inside consensus peaks, in the parent (light) and the evolved line (dark), mean ± s.e.m. per group, with WT on top, and +dim2 below. Above the bars are the Benjamini-Hochberg adjusted *P* of the paired Wilcoxon test (evolved versus parent) and under it the *P* of this change compared with the flanks of matched TEs (two-sided Mann-Whitney *U;* (Δ(evolved - parent) matched TEs %) versus (Δ(evolved - parent) passenger group %)).

**Supplementary Figure 10. Expression of each gene next to a new insertion or SNP, by distance from the site.** In all panels *x* = the position of the TE insertion (a-b) or SNP(c-d) site relative to the gene (kb; left of center = upstream of the gene start, center = inside the gene, right = downstream of the gene end) and *y* = expression (TPM, log scale, mean of three replicates). Grey dot = parent, circle evolved line, filled where DESeq2 gives an adjusted *P* < 0.05 and open otherwise, with an arrow from the parental to the evolved value (pink = up, teal = down); significant genes are labelled by gene number. **a)** Genes at the new insertions of WT R3 SC2, change in TPM from the WT parent (insert not present) to the evolved colony (insert present). **b)** Change in TPM of the same genes as in a) from the +dim2 parent (insert not present) to +dim2 R2 SC1 (insert not present). **c)** Genes at the new SNPs of +dim2 R2 SC1, change in TPM from the +dim2 parent (SNP not present) to the +dim2 R2 SC1 evolved colony (SNP present). **d)** Change in TPM for the same genes as in c) from the WT parent (SNP not present) to the WT R3 SC2 (SNP not present).

**Supplementary Figure 11. Phenotypes of the IPO323 lines evolved at 18 °C, relative to their own ancestor.** All values are log₂(evolved / ancestor of the same genotype) on a common y axis; blue = WT (-dim2), yellow = +dim2; circle =population, triangle = single colony, filled diamond = mean ± s.e. of the populations and open diamond of the single colonies. **a)** Area under the growth curve (eAUC) in GPL at 18°C, the evolution condition. **b)** Carrying capacity K from the logistic fit of the spore-density curve. **c)** Doubling speed, the ancestor’s doubling time over the evolved line’s. **d)** Select stress conditions or *in planta* virulence proxies, WT and +dim2 side by side within each measure: eAUC at 28°C, 1 mM H₂O₂ (oxidative stress) and 1 M KCl (osmotic stress); bixafen and propiconazole tolerance as the evolved over the ancestral EC₅₀, so that values above zero mean more tolerant; and necrotic leaf area and pycnidia density *in planta* relative to the ancestor of the same batch. Statistics are computed separately for populations and single colonies (n = 3 lines per genotype, 2 where a value is missing): WT against +dim2 by Welch’s t-test per measure and sample type, Benjamini-Hochberg corrected over the three parameters computed for 18°C, and other conditions separately.

**Supplementary Figure 12. Expansion of pilot/passenger families in natural *Zymoseptoria tritici* populations and proximity to genes. a)** Experimentally active LINE families gain and loss across *Z. tritici* global populations. Mean per-cluster Pearson χ² standardised residuals of strain copy-number affinity for each active family (red, positive affinity/attraction; green, negative affinity/repulsion). Centre-of-origin clusters show consistent negative affinities and derived populations positive affinities, confirming the expansion of experimentally active LINE families following the pathogen population dynamics. **b)** Permutation test (1000 permutations) of the mean distance from experimentally active LINE insertions to the nearest gene. The grey distribution is the randomised-placement null (Ev_perm). The observed value (Ev_obs, green) indicates insertions are located significantly further from genes than expected by chance (p = 0.001, Z = 12.6). **c)** Fraction of experimentally active LINE insertions within 3 kb of a gene compared against three null distributions (grey): random genomic placement, a size-matched resample of all other TEs, and a bootstrap of other LINE families. The observed fraction falls below every null (p < 0.001 in all three), showing the active families are gene-avoiding relative to random expectation, to other TEs, and to other LINEs.

**Supplementary Figure 13. RNA-seq quality control of the IPO323 samples. a)** Principal component analysis of TE-copy expression: the 1,082 TE copies with at least 10 reads over the 12 libraries, variance-stabilised (DESeq2). **b)** The same for the 11,853 genes with at least 10 reads. **c)** Fraction of the TElocal counts assigned to TE copies, per sample (bar = mean of three replicates, dots = replicates). Samples are the IPO323 WT and +dim2 parents and the evolved single colonies WT R3 SC2 and +dim2 R2 SC1, three replicates each, all mapped to the IPO323 WT-parent reference. Colour = genotype, filled = parent, open = evolved line.

**Supplementary Figure 14.** R**e**plicate **concordance and enrichment of the post-evolution ChIP-seq. (a-c)** Spearman correlation between all 12 ChIP samples (four lines × three biological replicates) of log₂(ChIP/input) in 5-kb bins, computed from the 1x-normalised coverage of each sample against the input of its own line (pseudocount 0.1), on the IPO323 WT-parent assembly; one matrix per mark, H3K4me2 **a)**; H3K9me3 **b)**; and H3K27me3 **c)**. Samples are ordered WT parent, WT R3 SC2, +dim2 parent, +dim2 R2 SC1; white lines separate the lines and tick labels are coloured by genotype (blue = WT/−dim2, yellow = +dim2). The colour scale starts at the lowest correlation of the figure, as all pairs exceed 0.83. **d)** The same correlations as points, one per sample pair, split into pairs of replicates of the same line and pairs of different lines; bar = median, printed above. **e)** Fraction of uniquely mapped read pairs in that sample’s own MACS2 peaks (FRiP), one point per replicate, filled = parents, open = evolved single colonies; bar = median per line.

## Table Legends

**Supplementary Table 1. Description of strains and evolved lines used in this study.**

**Supplementary Table 2. Genome-wide and TE-associated CpG methylation in the parent lines.**

**Supplementary Table 3. Methylation, point mutations, structural variants and transposable-element (TE) insertions in the evolved lines.**

**Supplementary Table 4. fam_1058 copies and their coding capacity in the four WT parental assemblies.**

**Supplementary Table 5. The new IPO323 WT insertions against the TE library and the parent genome.**

**Supplementary Table 6. Expression, methylation and mappability of the pilot, passenger and other TE copies in the IPO323 parents.**

**Supplementary Table 7. New single-nucleotide polymorphisms (SNPs) of the evolved IPO323 WT lines and the genes in their proximity.**

**Supplementary Table 8. New single-nucleotide polymorphisms (SNPs) of the evolved IPO323 +dim2 lines and the genes in their proximity.**

**Supplementary Table 9. New transposable-element insertions of the evolved IPO323 WT lines and the genes in their proximity.**

**Supplementary Table 10. Transcription-factor motifs enriched in the new insertions and the old passenger copies.**

**Supplementary Table 11. Plasmids and primers used in this study.**

**Supplementary Table 12. PacBio HiFi sequencing of the ancestors and the evolved lines. Supplementary Table 13. Assembly and scaffolding of the six de novo assemblies.**

**Supplementary Table 14. RNA-seq libraries and mapping statistics. Supplementary Table 15. ChIP-seq libraries and mapping statistics.**

**Supplementary Table 16: *Zymoseptoria tritici* population metadata and results for native dim2 gene search in draft genomes.**

