## Supplementary Fig. for "A pilot-passengers LINE system generates chromatin and cis-regulatory variation in a fungal pathogen"

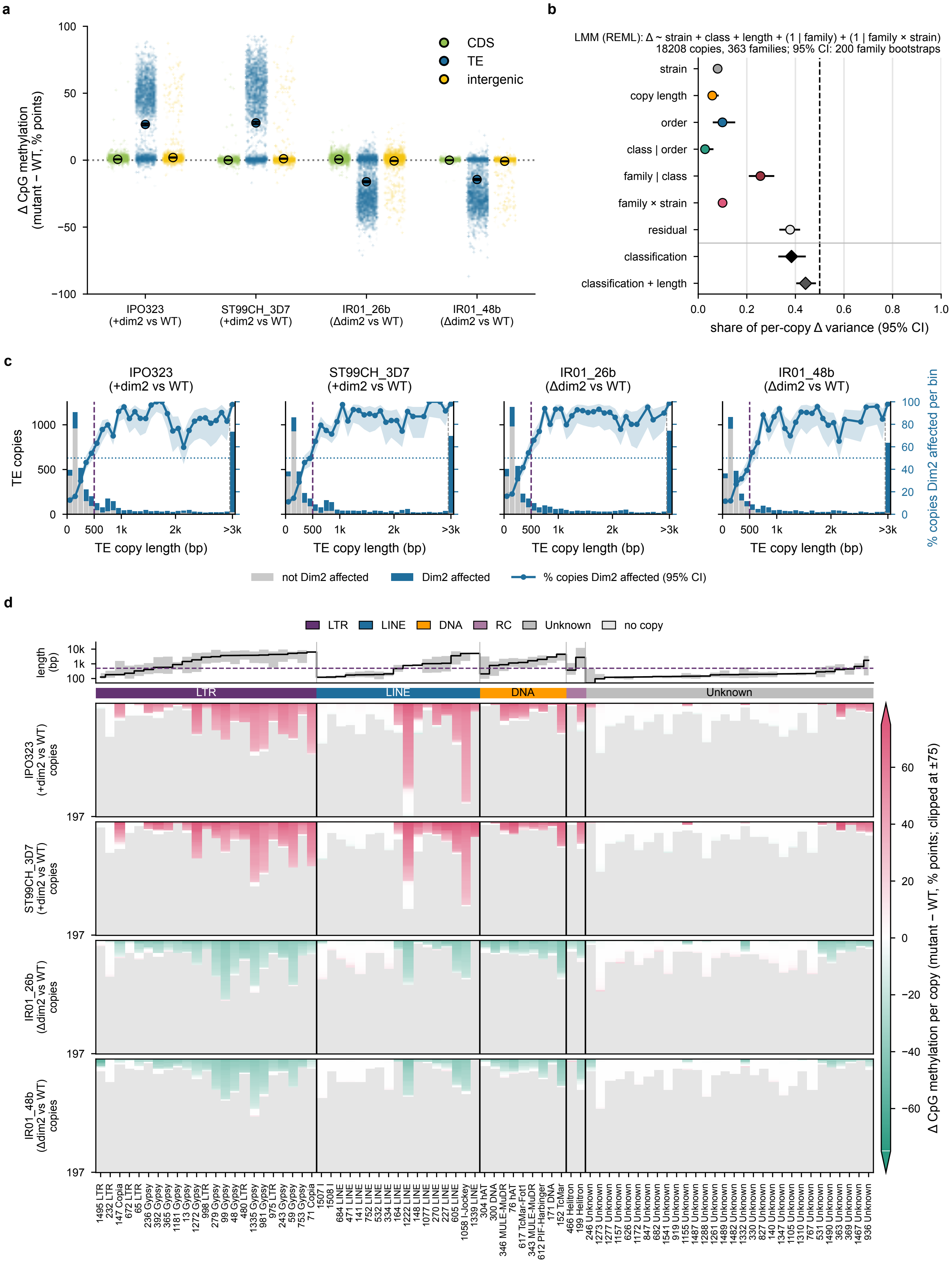


**Supplementary Figure 1**. See next page for caption.

**Supplementary Figure 1. Dim2-dependent CpG methylation in the isogenic parental strains.** a) Change in CpG methylation by genomic context. Shows the methylation difference (mutant - WT, percentage points) per feature in coding sequence (CDS), transposable elements (TE) and intergenic regions for each isogenic pair. Contexts are mutually exclusive and assigned in priority CDS > TE > intergenic. Feature methylation is the mean over CpG sites with data, and only features with ≥5 CpG sites in both genotypes are included (n[CDS] 25,027-25,649; n[TE] 4,204-4,816; n[intergenic] 18,316-18,877). Points show a random subset of at most 3,000 individual features per strain and context. b) Sources of variation in the Dim2-dependent methylation change among TE copies. The plot shows the share of variance in per-copy Δ (+dim2 - -dim2) CpG methylation explained by each component of a linear mixed model fitted by REML. “Classification” is the sum of order, class and family. Points show estimates and lines 95% CIs from 200 bootstrap resamples of families. c) Dim2-dependent methylation by TE copy length in each isogenic pair. Bars show the number of TE copies per 100-bp length bin (copies >3 kb pooled), divided into copies affected by Dim2 (methylation gain >10 percentage points with functional dim2; blue) and unaffected copies (grey). The plotted line shows the percentage of affected copies per bin, with 95% Wilson CIs, for bins with ≥20 copies. The dashed line marks 50% of copies at a given length bracket. All TE copies with ≥5 CpG sites in both genotypes are included. d) Per-copy methylation change across TE families. The heatmap shows Δ (mutant - WT, percentage points) CpG methylation for every copy of the families from the shared Z. tritici TE library with ≥20 copies in at least one strain. There is one row block per strain, and columns are families grouped by order and sorted by median copy length (short to long). Within each family, copies are sorted from the largest to the smallest Dim2-dependent gain. The colour scale is clipped at ±75 points, and grey marks families with no copy in that strain. The top track shows the median copy length per family with its interquartile range (log scale).

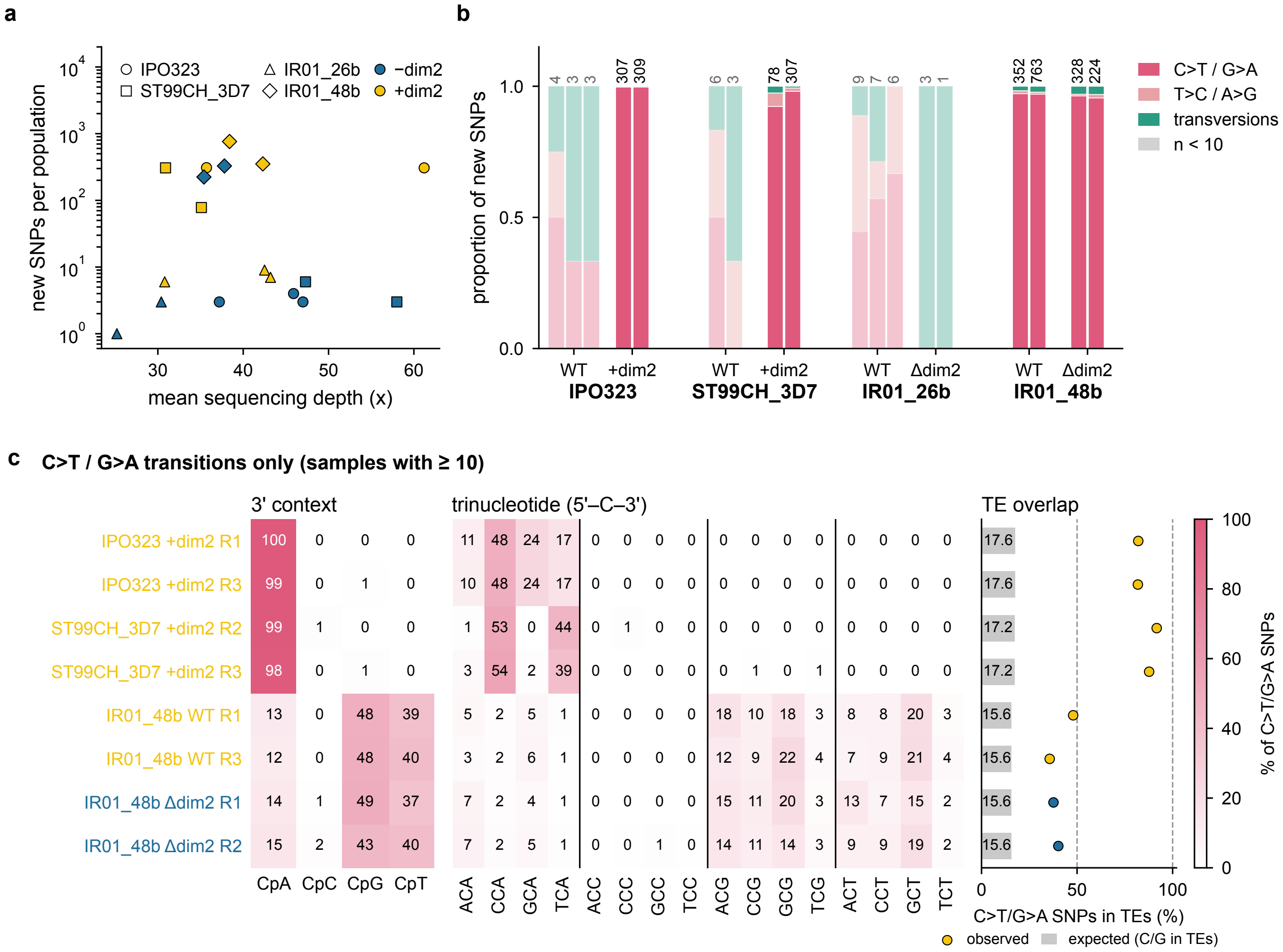


**Supplementary Figure 2. New point mutations in the evolved lines.** a) Number of new SNPs per population against mean nuclear sequencing depth of the reads used for SNP calling (log scale). Colour shows dim2 status (blue, -dim2; yellow, +dim2) and marker shape the genetic background (circle, IPO323; square, ST99CH_3D7; triangle, IR01_26b; diamond, IR01_48b). b) Substitution classes of the new SNPs per population: C>T/G>A transitions, T>C/A>G transitions and transversions, as proportions of all new SNPs in that population; numbers above the bars are the total SNPs. Populations with fewer than 10 SNPs are shown in transparent colors and are excluded from panel c). c) Sequence context of C>T/G>A transitions per population: the 3′ base (CpA, CpC, CpG, CpT), the trinucleotide context (5′-NCN-3′), and the percentage of C>T/G>A transitions inside annotated TEs beside its expected value. Heatmap gives the percentage of C>T/G>A transitions. Only populations with ≥10 C>T/G>A transitions are shown. The expected value is the share of all genomic C and G bases that lie inside a TE, so it is the percentage expected if C>T/G>A mutations arose at C/G sites independently of TE annotation.

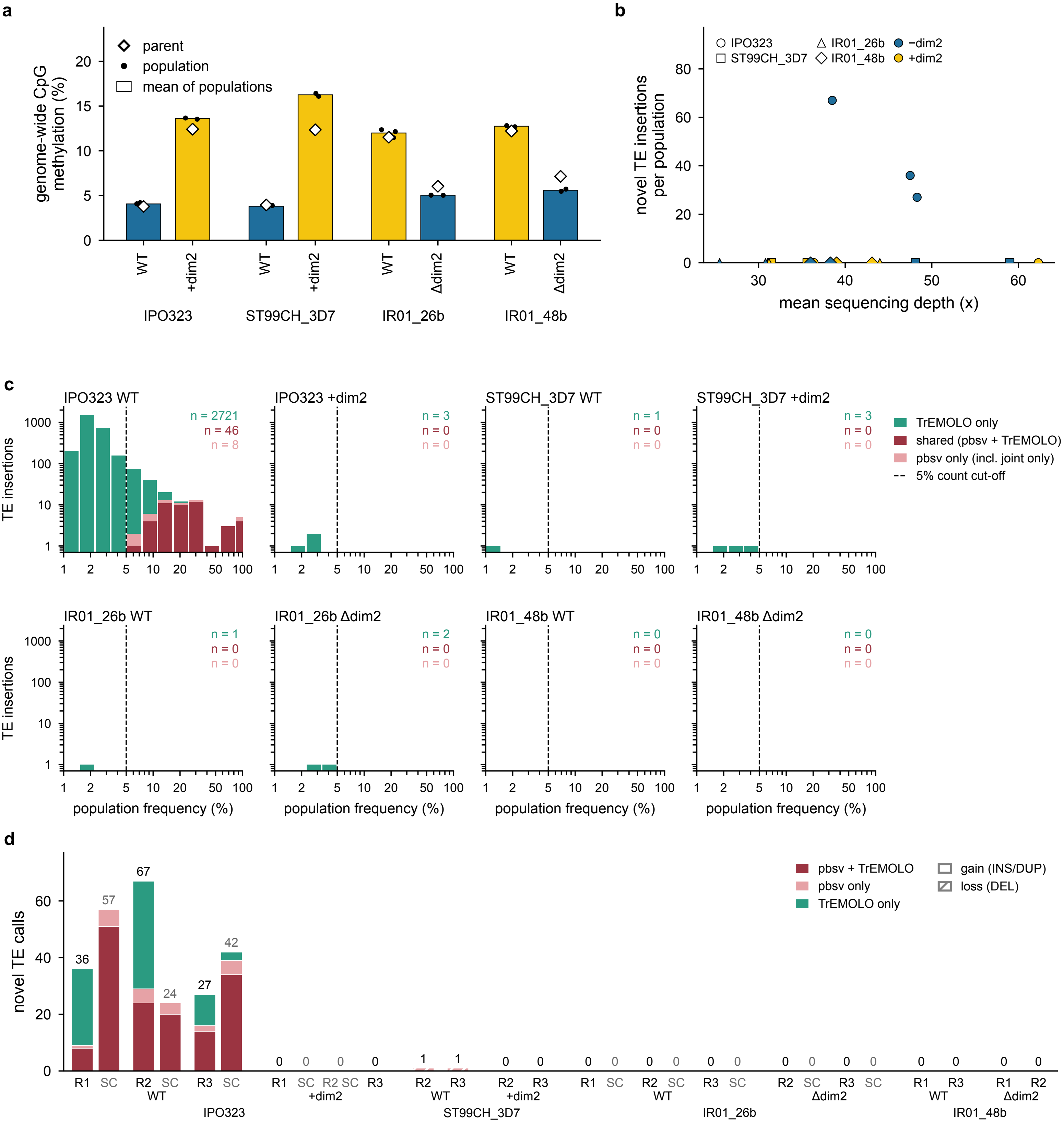


**Supplementary Figure 3. Methylation, sequencing depth and TE insertions in the evolved lines.** a) Genome-wide CpG methylation of parents and evolved populations. Per line, the open diamond marks the parent, dots the replicate populations and the bar their mean. Colour shows dim2 status (blue, -dim2; yellow, +dim2). b) Novel TE insertions per population (pbsv TE insertions/duplications plus TrEMOLO-only insertions) against mean nuclear sequencing depth. Colour shows dim2 status; marker shape shows strain (circle, IPO323; square, ST99CH_3D7; triangle, IR01_26b; diamond, IR01_48b). c) Population frequency of novel TE gains, one panel per line with the replicates pooled, in 12 equal log-width bins from 1 to 100% (log y axis). Bars are stacked by caller: pbsv + TrEMOLO (dark red), pbsv only (pink), TrEMOLO only (green). Dashed line: the 5% frequency cut-off for insertions considered in the study. d) Novel TE calls by caller for the populations, and where sequenced, the single colony of the same replicate (SC) filtered by frequency (>5% in population; >50% in single colonies). Solid bars are TE gains (insertions/duplications); hatched bars are TE losses (deletions); numbers are all TE calls.

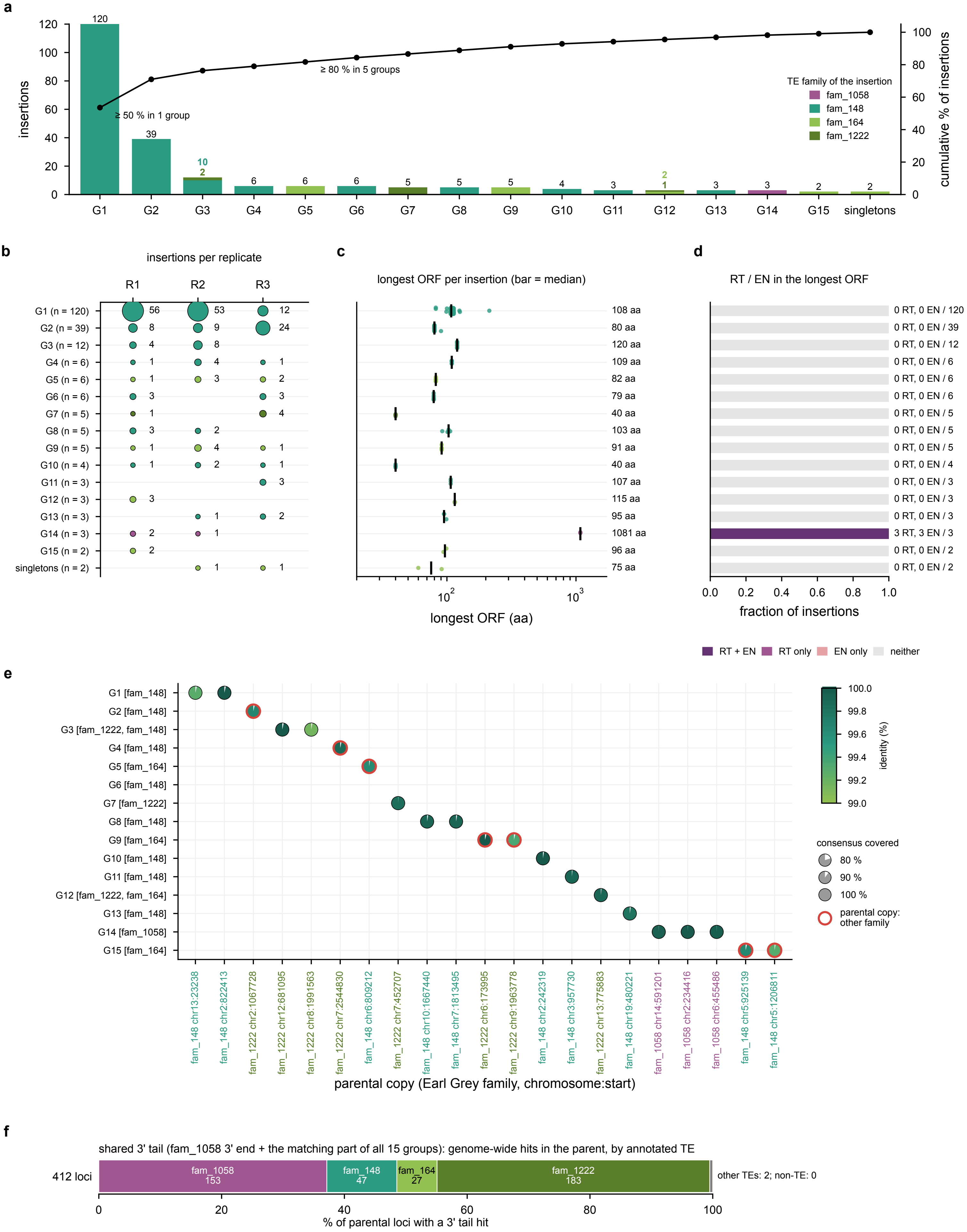



**Supplementary Figure 4.** See next page for caption.

**Supplementary Figure 4. Sequence groups of the new IPO323 WT insertions.** a) Insertions per sequence group, largest group first and singletons pooled last, stacked by the TE-family annotation of the insertions; line (right axis) = cumulative percentage of all insertions. b) Insertions of each group per replicate; dot area ~ insertions, with an insertion found in more than one replicate counted in each. c) Longest ATG-initiated ORF per insertion (dots) with the median per group (bar); the dashed line is ORF2 of the transposed fam_1058 copy (1,081 aa). d) Fraction of each group's insertions whose longest ORF carries an RT (RVT_1) or EN (ERT) domain (hmmsearch, gathering cut-off). b-d share the group rows and their order with a. e) Parental copies matching each group consensus: rows = groups, columns = copies in the IPO323 WT parent with a >= 99% identical match covering >= 80% of the consensus. Dot colour = identity, dot area = fraction of the consensus covered; column label = its Earl Grey annotation; a red outline marks a parental copy annotated as a family that none of the group’s insertions carries. f) Genome-wide loci in the parent with a blastn hit of the shared 3’ tails, the fam_1058 3’ tails and the matching part of every group consensus, merged into unique loci (>= 50 bp aligned, E <= 1e-5).

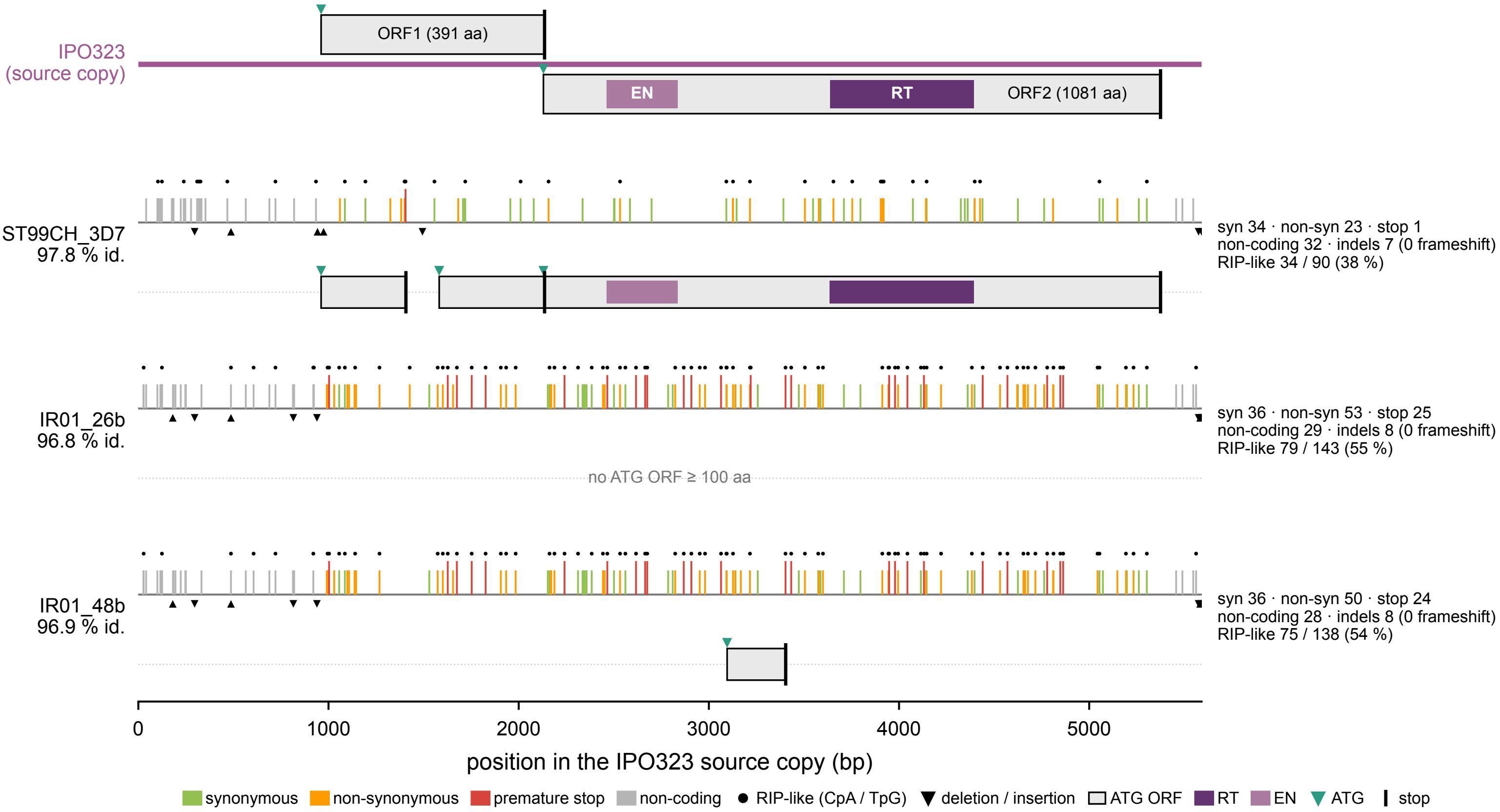



**Supplementary Figure 5. The transposed fam_1058 LINE of IPO323 compared with most intact fam_1058 copies in ST99CH_3D7, IR01_26b and IR01_48b.** The mobilized fam_1058 element from the IPO323 WT parent is shown at the top as the reference. Its annotation gives the two open reading frames, ORF1 and ORF2, with initiation codons marked by triangles and stop codons by vertical bars. Below each, are a full-length fam_1058 copy of ST99CH_3D7 and the most intact copies from IR01_26b and IR01_48b, drawn in reference coordinates. For each aligned copy, the upper lane marks every difference from the reference: substitutions are colored by class as synonymous, non-synonymous, premature stop or non-coding. Substitutions consistent with Repeat-induced point mutations (RIP) (C>T in a CpA context, or G>A in TpG on the opposite strand) carry a dot above the lane. Indels are shown as triangles below the lane, pointing down for deletions and up for insertions relative to the reference. The lower lane shows each copy's own coding potential rather than the reference's: open reading frames of at least 100 codons on the sense strand, reverse transcriptase and endonuclease domain hits, and the copy's own start and stop codons. The right-hand panel reports, per copy, overall nucleotide identity to the reference and the proportion of substitutions that are RIP-like.

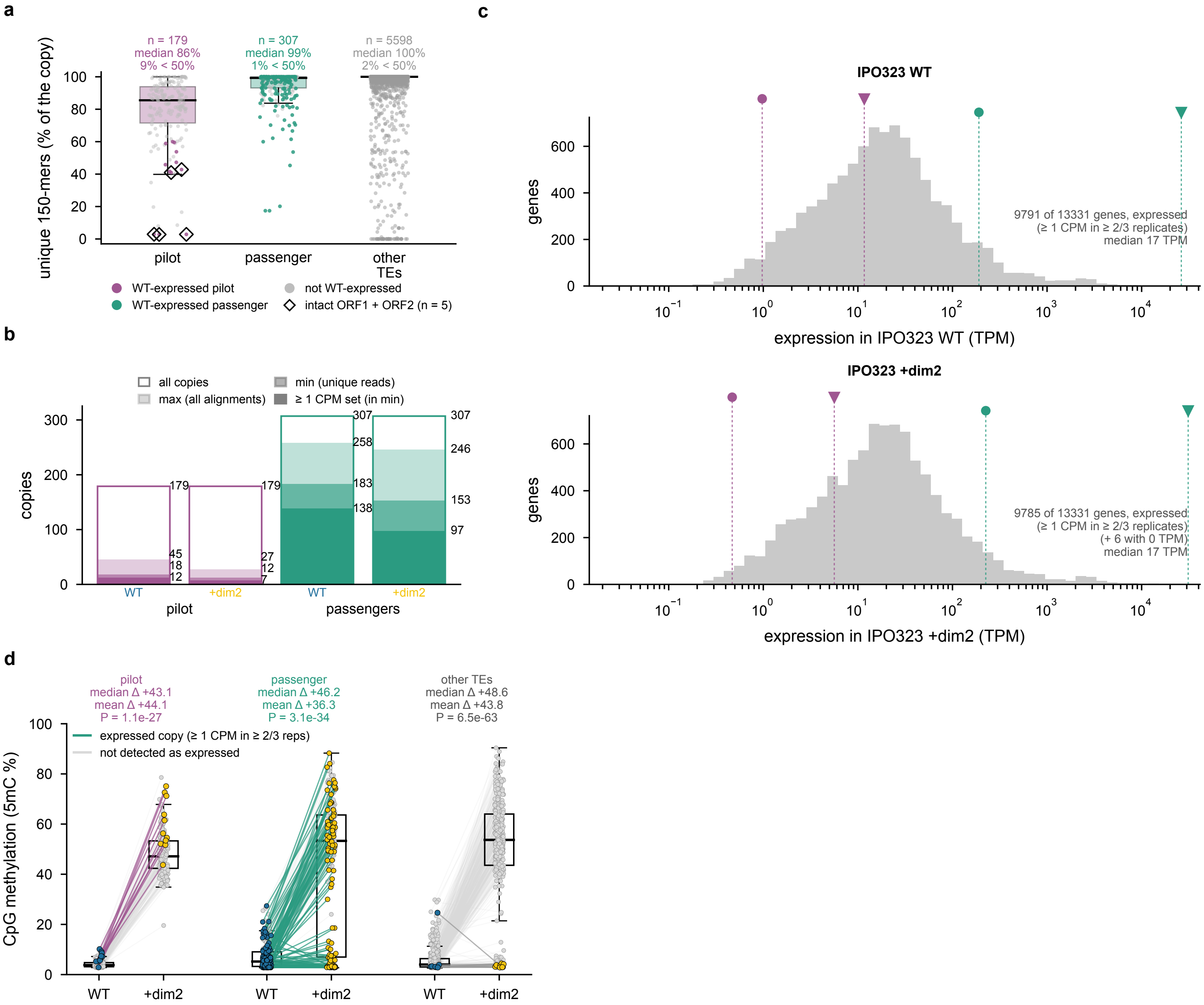



**Supplementary Figure 6. Quantifying pilot and passenger copies, and their expression and methylation in the IPO323 parents.** a) Mappability of every TE copy: percentage of its 150-mers that occur exactly once in the IPO323 WT-parent assembly. Box = median and interquartile range, dots = copies; copies expressed in WT (>= 1 CPM in >= 2 of 3 replicates) are in the group colour and the rest are in grey. Pilot n = 179, median 86%; passenger n = 307, median 99%; other TEs n = 5,598, median 100%. Open diamonds are the five copies with an intact ORF1 and ORF2. b) Number of pilot and passenger copies with unique and multimapped RNAseq reads. Open bar = all copies of the group; shaded light to dark = the maximum set (all alignments, multimapping reads distributed), the minimum set (uniquely mapped reads only) and the >= 1 CPM set used throughout the analysis. c) Expression of the 9,791 expressed genes (>= 1 CPM in >= 2 of 3 replicates in either genotype; TPM, log scale, mean of 3 replicates) in IPO323 WT (top) and +dim2 (bottom), median 17 TPM. Markers: the family-level TPM of the pilot and of the passengers (triangle; sum over the copies of the group, which does not depend on how multimapping reads are split) and that total divided by the copies expressed in WT (circle). d) CpG methylation per copy in WT and +dim2 for every pilot and passenger copy >= 500 bp with methylation data and for the length- and CpG-matched other-TE control. Lines join the same copy; copies detected as expressed are drawn in the group colour, the rest in grey. Box = median and interquartile range; two-sided paired Wilcoxon signed-rank per group compare 5mC levels in WT and +dim2 (pilot n = 158, median change +43.1 points, P = 1.1e-27; passengers n = 230, +46.2, P = 3.1e-34; matched other TEs n = 388, +49.5, P = 1.6e-64).

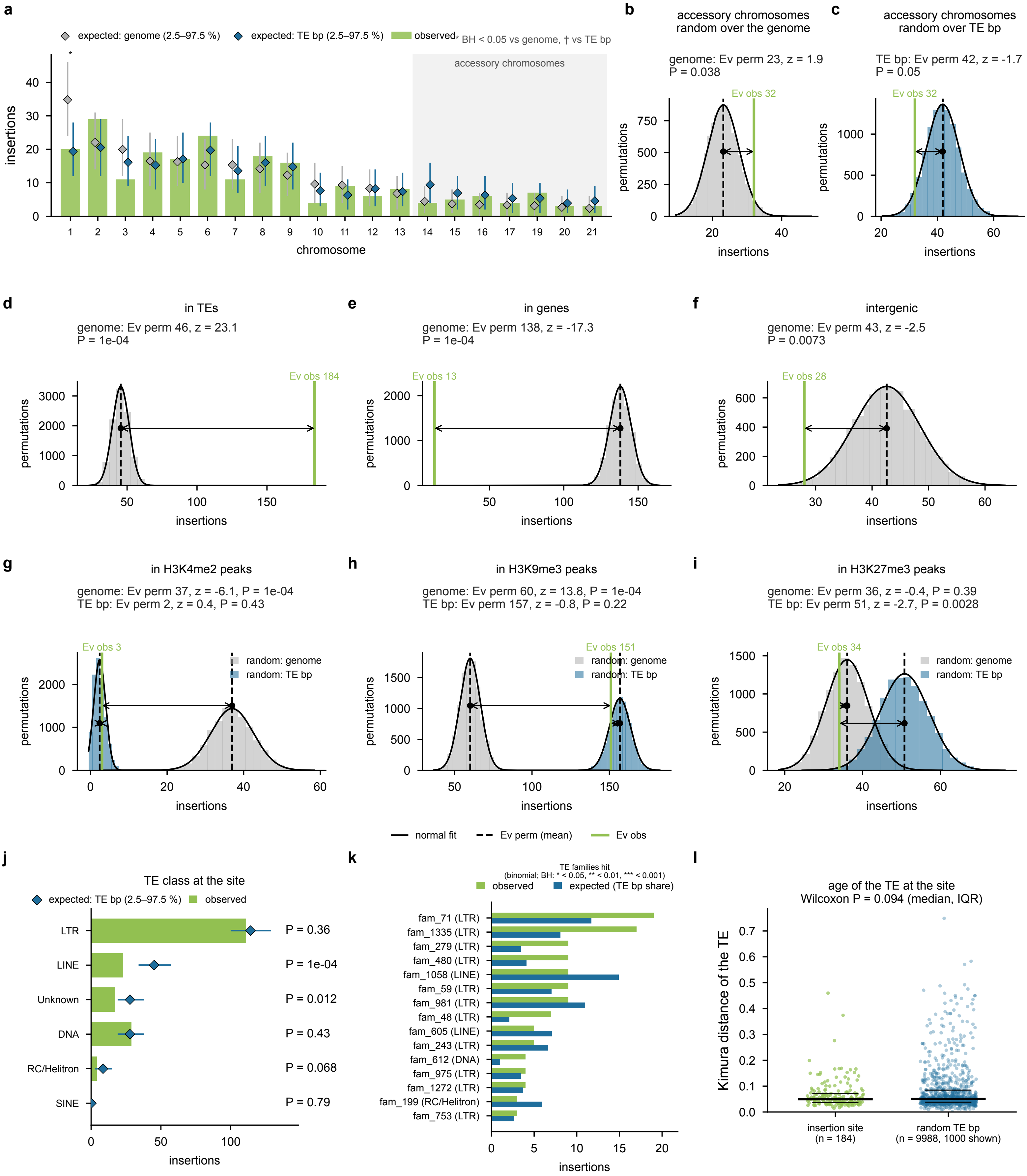



**Supplementary Figure 7.** See next page for caption.

**Supplementary Figure 7. Location preference of accumulated new TE insertions in IPO323 wild type (WT).** New TE insertions of IPO323 WT are compared with 10,000 random placements (i) uniformly over the genome (“genome”) and (ii) uniformly over TE sequence only (“TE”). a) Insertions per chromosome: observed (bars) and expected from the genome (gray) and TE (blue) permutations (diamond, mean; line, 2.5–97.5 %). Chromosomes where the observed count falls outside the permuted distribution are marked (two-sided binomial test, Benjamini-Hochberg correction; * $P < 0.05$, ** $< 0.01$, *** $< 0.001$). In the histograms (b-i) bars are permuted values, with a fitted normal curve; dashed lines are permutation mean; the green line is the observed value and z-score and raw permutation P are annotated above each panel. b-c) Insertions on accessory chromosomes (chromosomes 14–21), with placement over the genome (b) and over TE sequence (c). d–f) Insertions in TEs (d), genes (e) and intergenic sequence (f), placement over the genome. g–i) Insertions in H3K4me2 (g), H3K9me3 (h) and H3K27me3 (i) peaks, placement over the genome and over TE sequence. j) TE class of the copy at the insertion site: observed and expected for placement over TE sequence. k) TE families hit, relative to each family’s share of TE sequence (two-sided binomial test, Benjamini-Hochberg correction over the families; * $P < 0.05$, ** $< 0.01$, *** $< 0.001$). l) Kimura-2P divergence of the copy at the insertion site compared with random positions within TEs (two-sided Wilcoxon rank-sum).

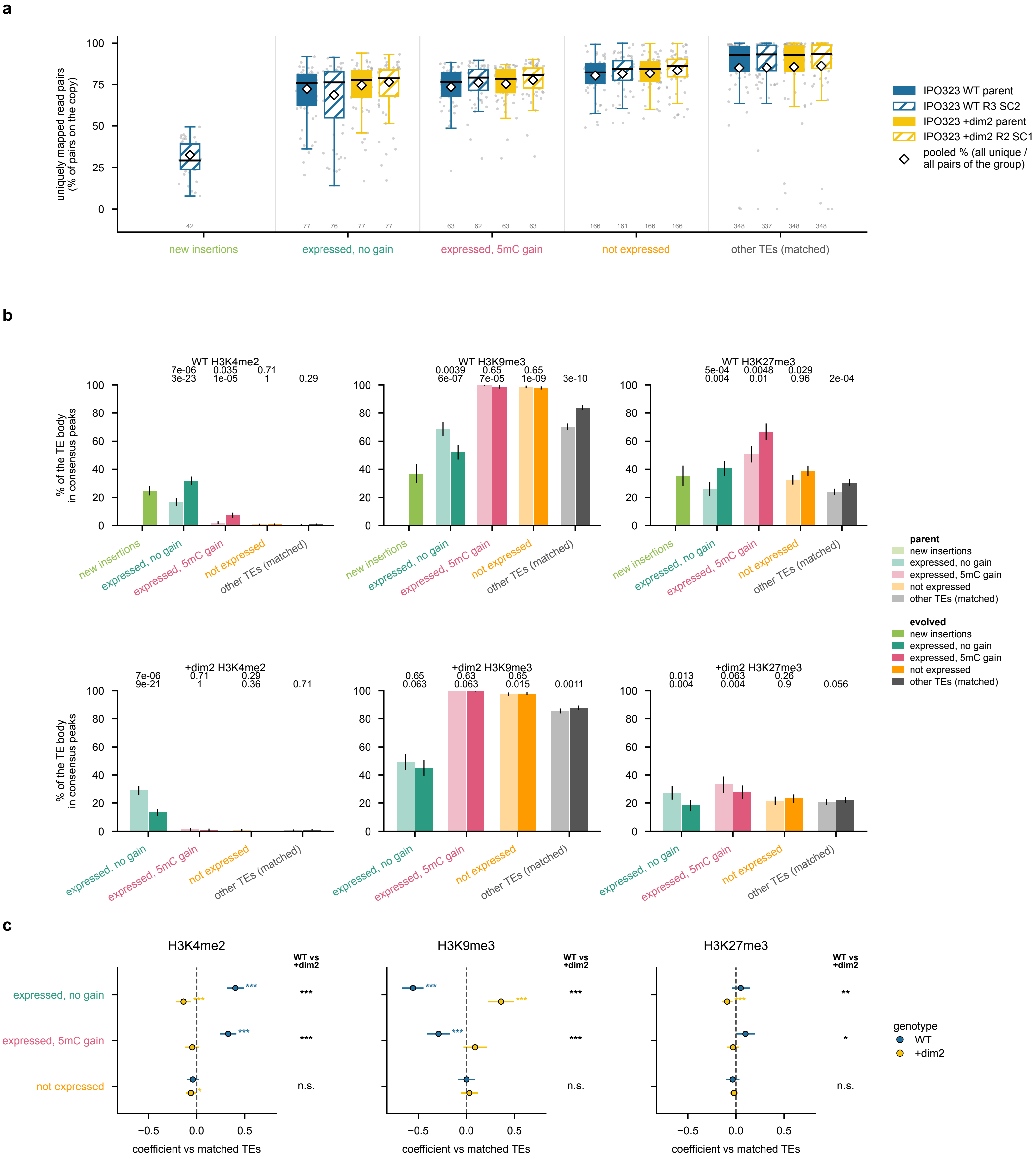


**Supplementary Figure 8.** See next page for caption.

**Supplementary Figure 8. Mappability and chromatin of new and pre-existing passenger copies.** a) Mappability of new and existing passenger copies. The percentage of the read pairs on each copy that map uniquely (MAPQ ≥ 30), pooling the ChIP libraries (three marks x three replicates) and the input of that line, for all four lines on their own assemblies. Box = median and interquartile range, points = copies. b) Peak coverage of the TE bodies. The percentage of body base pairs inside consensus peaks, each line on its own assembly. Rows = WT and +dim2, columns = marks; per group the parent is light and the evolved line dark; bars - mean ± s.e.m. Above the bars are the Benjamini-Hochberg adjusted P of the paired Wilcoxon test (evolved versus parent) and under it the P of this change compared with the matched other TEs (two-sided Mann-Whitney U; (Δ(evolved - parent) other TEs %) versus (Δ(evolved - parent) passenger group %)). c) Change of TE-body enrichment during evolution relative to other matched TEs. ANCOVA of the body genome z in the evolved line on the parental value plus copy group, with the matched other TEs as reference, computed on the same copies in WT (parent → WT R3 SC2) and +dim2 (parent → +dim2 R2 SC1). Points are the adjusted difference from the matched other TEs ± 95% CI. The right-hand column gives the WT - +dim2 contrast from the subgroup x genotype term of a single model fitted over both genotypes (after ~ before x genotype + subgroup x genotype). Asterisks are two-sided t-tests on the respective coefficients, Benjamini-Hochberg adjusted across all marks, genotypes and subgroups within each model; * $P < 0.05$, ** $< 0.01$, *** $< 0.001$.

**a**

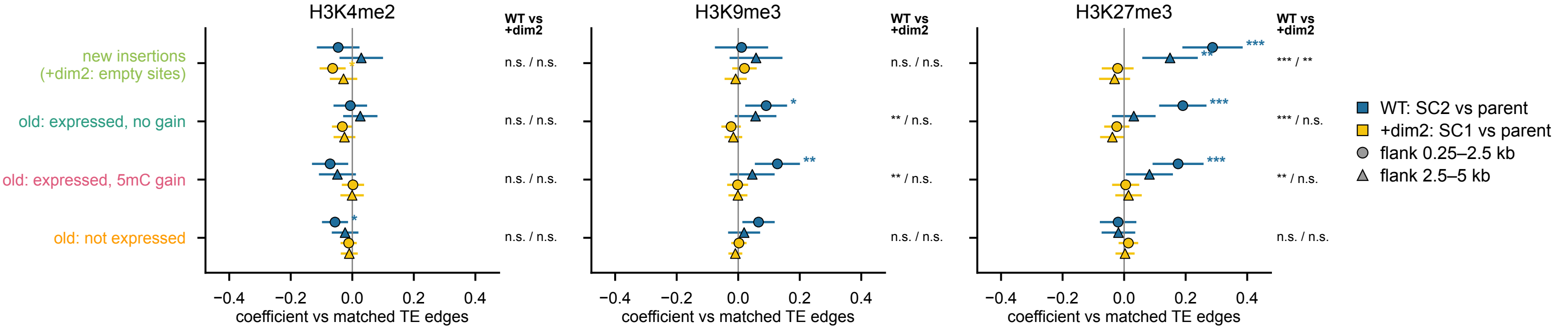



**b**

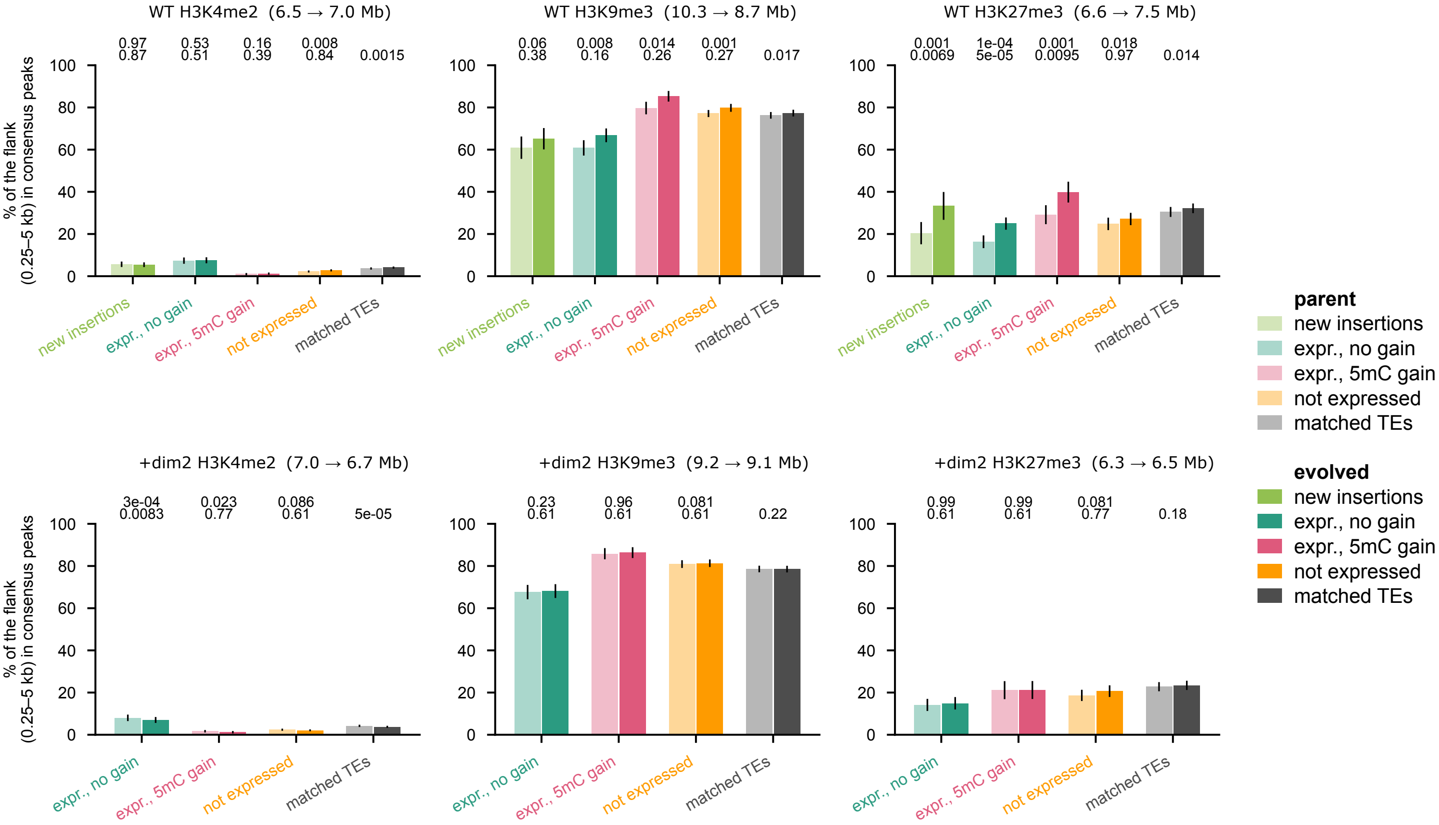



**Supplementary Fig. 9. Chromatin change in the flanks of new and pre-existing passenger copies.** a) Change of passenger flank enrichment relative to other matched TEs. Flank level in the evolved line regressed on the parental level plus copy group, with the matched other-TE edges as reference, in WT (blue) and +dim2 (yellow). Points are adjusted difference from the matched edges ± 95 % CI, for the 0.25-2.5 kb (circles) and 2.5-5 kb (triangles) flanks. The right-hand column gives the WT - +dim2 contrast from the subgroup x genotype term of a single model fitted over both genotypes (after ~ before x genotype + subgroup x genotype). Asterisks are two-sided t-tests on the respective coefficients, Benjamini-Hochberg adjusted across all marks, genotypes and subgroups within each model; * $P < 0.05$, ** $< 0.01$, *** $< 0.001$. b) Peak coverage of the flanks. The percentage of the 0.25-5 kb flank base pairs inside consensus peaks, in the parent (light) and the evolved line (dark), mean ± s.e.m. per group, with WT on top, and +dim2 below. Above the bars are the Benjamini-Hochberg adjusted P of the paired Wilcoxon test (evolved versus parent) and under it the P of this change compared with the flanks of matched TEs (two-sided Mann-Whitney U; (Δ(evolved - parent) matched TEs %) versus (Δ(evolved - parent) passenger group %)).

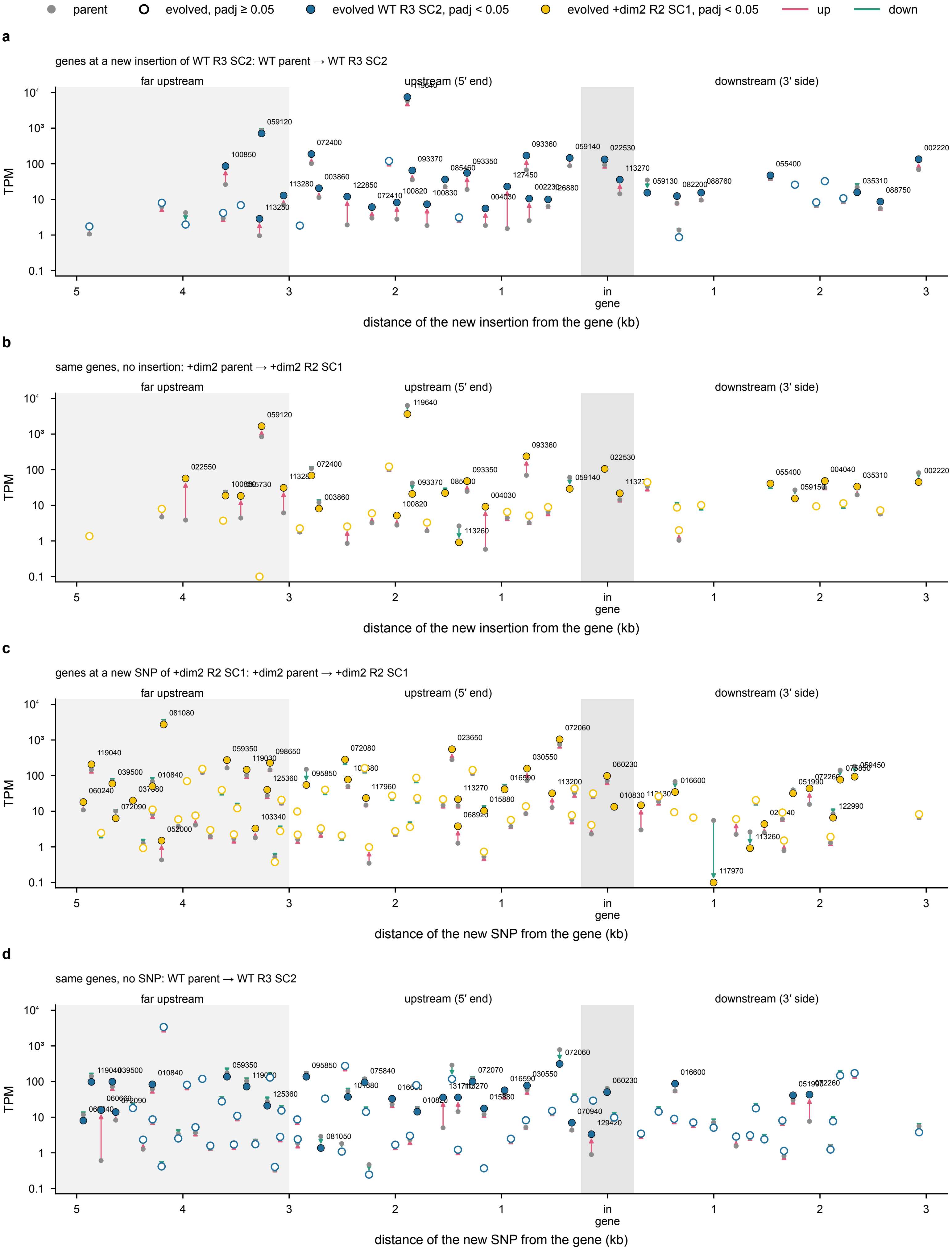


**Supplementary Figure 10.** See next page for caption.

**Supplementary Figure 10. Expression of each gene next to a new insertion or SNP, by distance from the site.** In all panels x = the position of the TE insertion (a-b) or SNP(c-d) site relative to the gene (kb; left of center = upstream of the gene start, center = inside the gene, right = downstream of the gene end) and y = expression (TPM, log scale, mean of three replicates). Grey dot = parent, circle evolved line, filled where DESeq2 gives an adjusted $P < 0.05$ and open otherwise, with an arrow from the parental to the evolved value (pink = up, teal = down); significant genes are labelled by gene number. a) Genes at the new insertions of WT R3 SC2, change in TPM from the WT parent (insert not present) to the evolved colony (insert present). b) Change in TPM of the same genes as in a) from the +dim2 parent (insert not present) to +dim2 R2 SC1 (insert not present). c) Genes at the new SNPs of +dim2 R2 SC1, change in TPM from the +dim2 parent (SNP not present) to the +dim2 R2 SC1 evolved colony (SNP present). d) Change in TPM for the same genes as in c) from the WT parent (SNP not present) to the WT R3 SC2 (SNP not present).

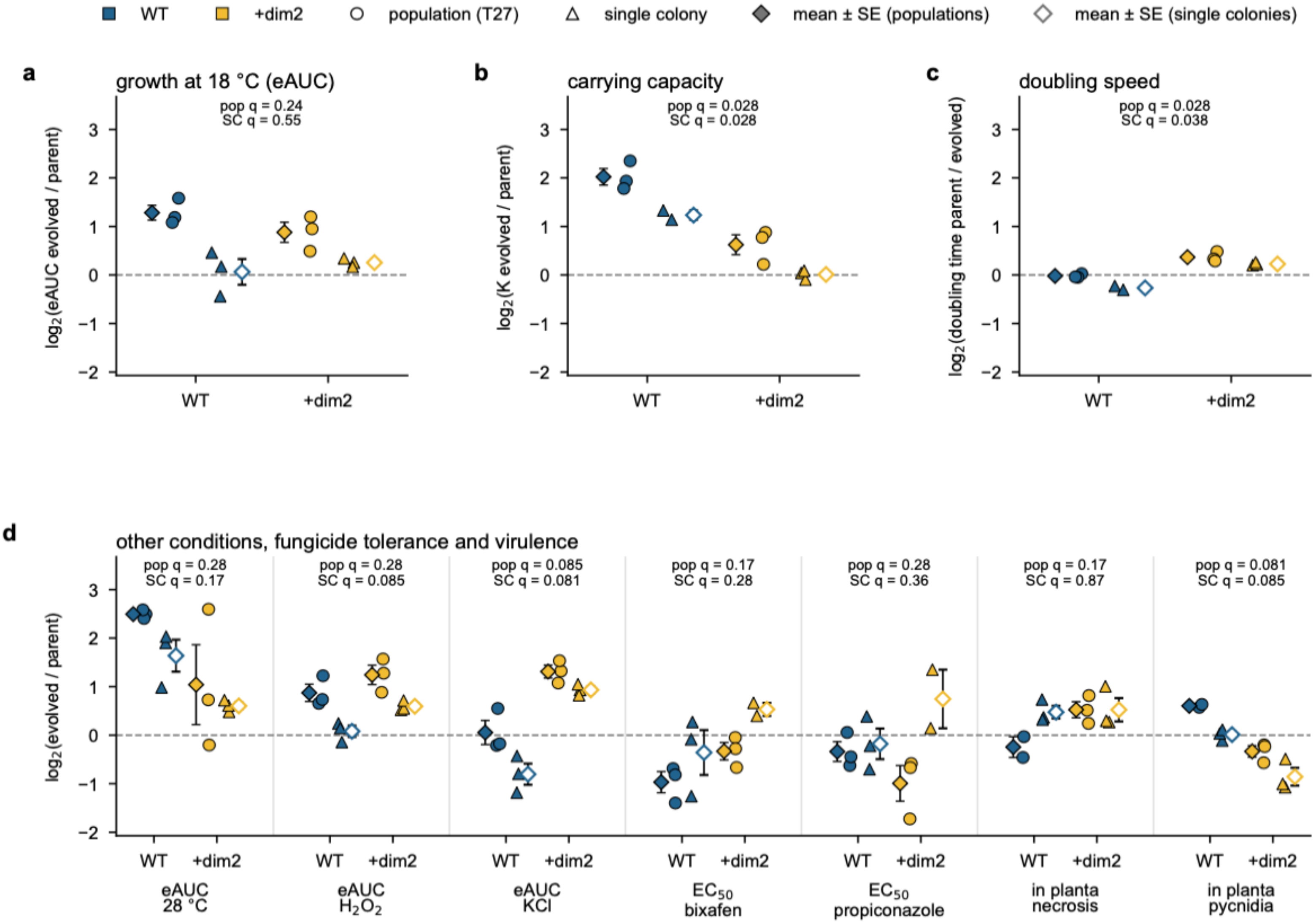


**Supplementary Figure 11. Phenotypes of the IPO323 lines evolved at 18 °C, relative to their own ancestor.** All values are $log_2$(evolved / ancestor of the same genotype) on a common y axis; blue = WT (-dim2), yellow = +dim2; circle =population, triangle = single colony, filled diamond = mean ± s.e. of the populations and open diamond of the single colonies. a) Area under the growth curve (eAUC) in GPL at 18°C, the evolution condition. b) Carrying capacity K from the logistic fit of the spore-density curve. c) Doubling speed, the ancestor's doubling time over the evolved line's. d) Select stress conditions or in planta virulence proxies, WT and +dim2 side by side within each measure: eAUC at 28°C, 1 mM $H_2O_2$ (oxidative stress) and 1 M KCl (osmotic stress); bixafen and propiconazole tolerance as the evolved over the ancestral $EC_{50}$, so that values above zero mean more tolerant; and necrotic leaf area and pycnidia density in planta relative to the ancestor of the same batch. Statistics are computed separately for populations and single colonies (n = 3 lines per genotype, 2 where a value is missing): WT against +dim2 by Welch's t-test per measure and sample type, Benjamini-Hochberg corrected over the three parameters computed for 18°C, and other conditions separately.

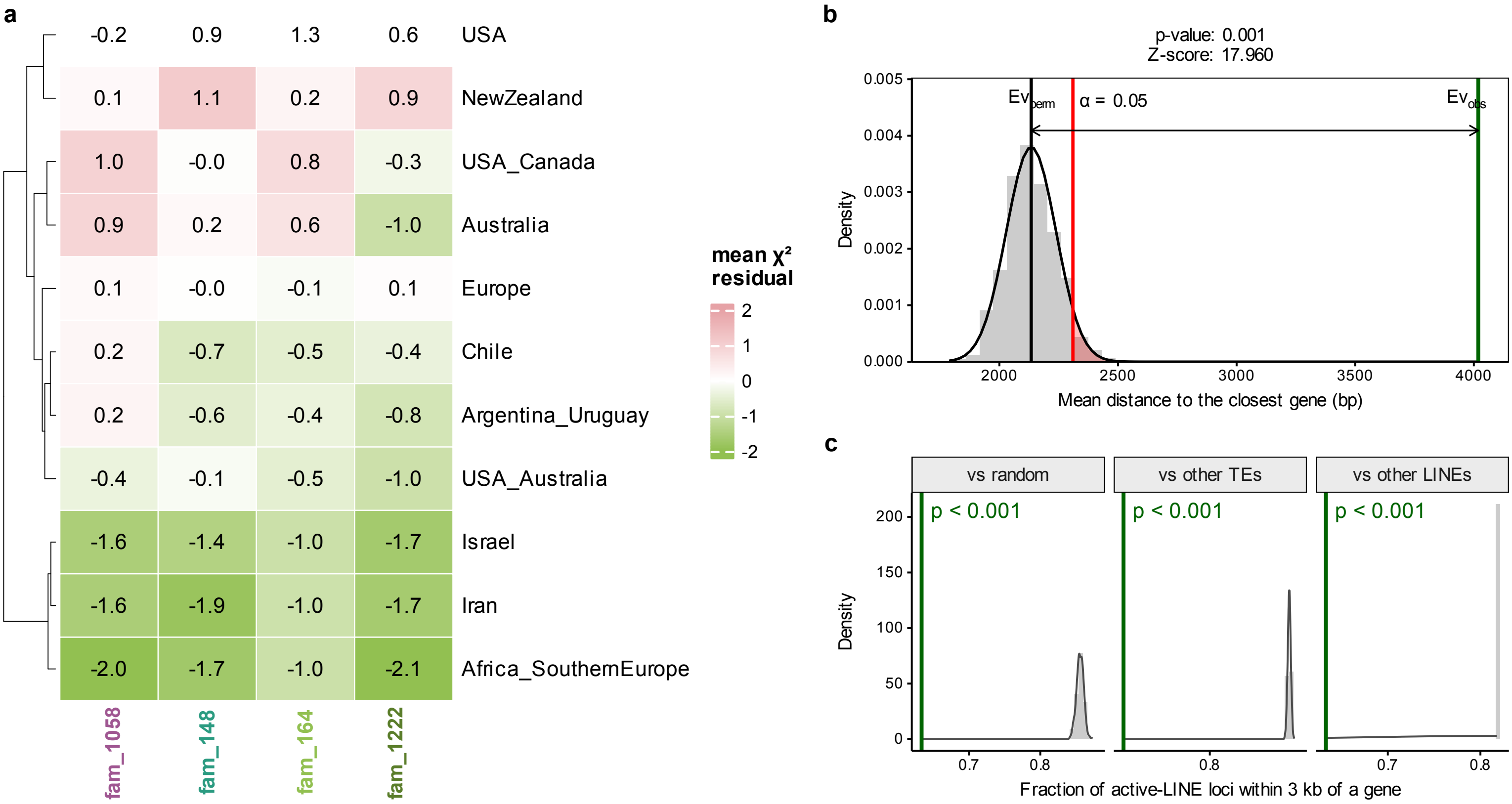



**Supplementary Figure 12. Expansion of pilot/passenger families in natural *Zymoseptoria tritici* populations and proximity to genes.** a) Experimentally active LINE families gain and loss across Z. tritici global populations. Mean per-cluster Pearson $\chi^2$ standardised residuals of strain copy-number affinity for each active family (red, positive affinity/attraction; green, negative affinity/repulsion). Centre-of-origin clusters show consistent negative affinities and derived populations positive affinities, confirming the expansion of experimentally active LINE families following the pathogen population dynamics. b) Permutation test (1000 permutations) of the mean distance from experimentally active LINE insertions to the nearest gene. The grey distribution is the randomised-placement null (Ev_perm). The observed value (Ev_obs, green) indicates insertions are located significantly further from genes than expected by chance ($p = 0.001$, $Z = 12.6$). c) Fraction of experimentally active LINE insertions within 3 kb of a gene compared against three null distributions (grey): random genomic placement, a size-matched resample of all other TEs, and a bootstrap of other LINE families. The observed fraction falls below every null ($p < 0.001$ in all three), showing the active families are gene-avoiding relative to random expectation, to other TEs, and to other LINEs.

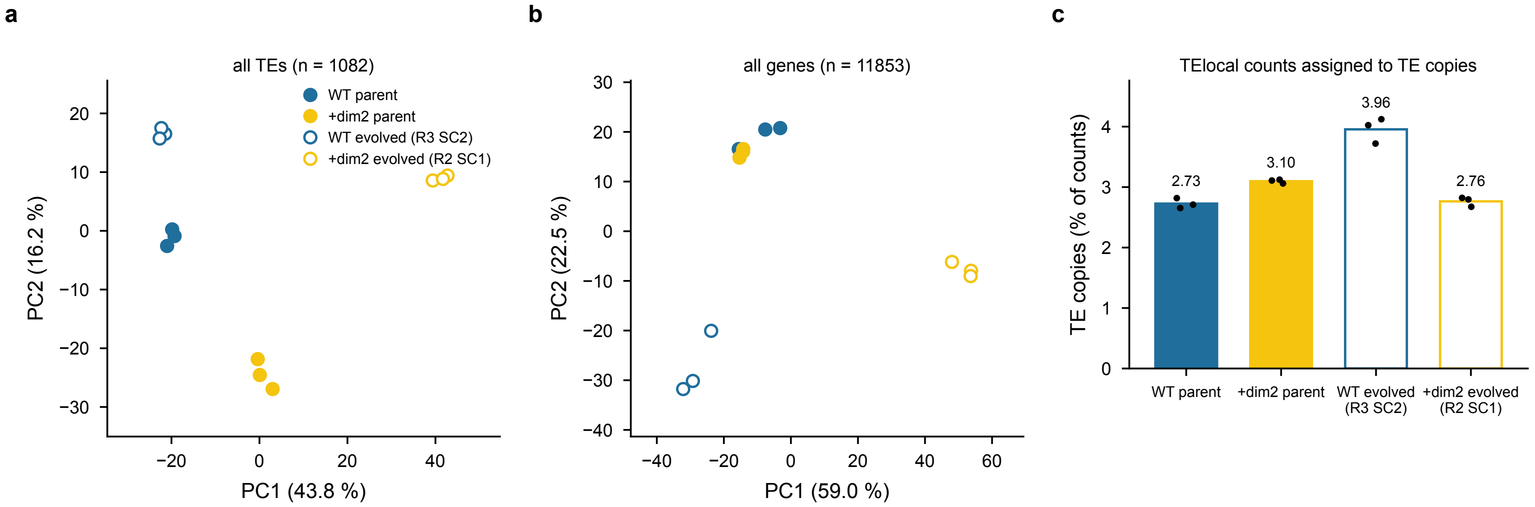


**Supplementary Figure 13. RNA-seq quality control of the IPO323 samples.** a) Principal component analysis of TE-copy expression: the 1,082 TE copies with at least 10 reads over the 12 libraries, variance-stabilised (DESeq2). b) The same for the 11,853 genes with at least 10 reads. c) Fraction of the TElocal counts assigned to TE copies, per sample (bar = mean of three replicates, dots = replicates). Samples are the IPO323 WT and +dim2 parents and the evolved single colonies WT R3 SC2 and +dim2 R2 SC1, three replicates each, all mapped to the IPO323 WT-parent reference. Colour = genotype, filled = parent, open = evolved line.

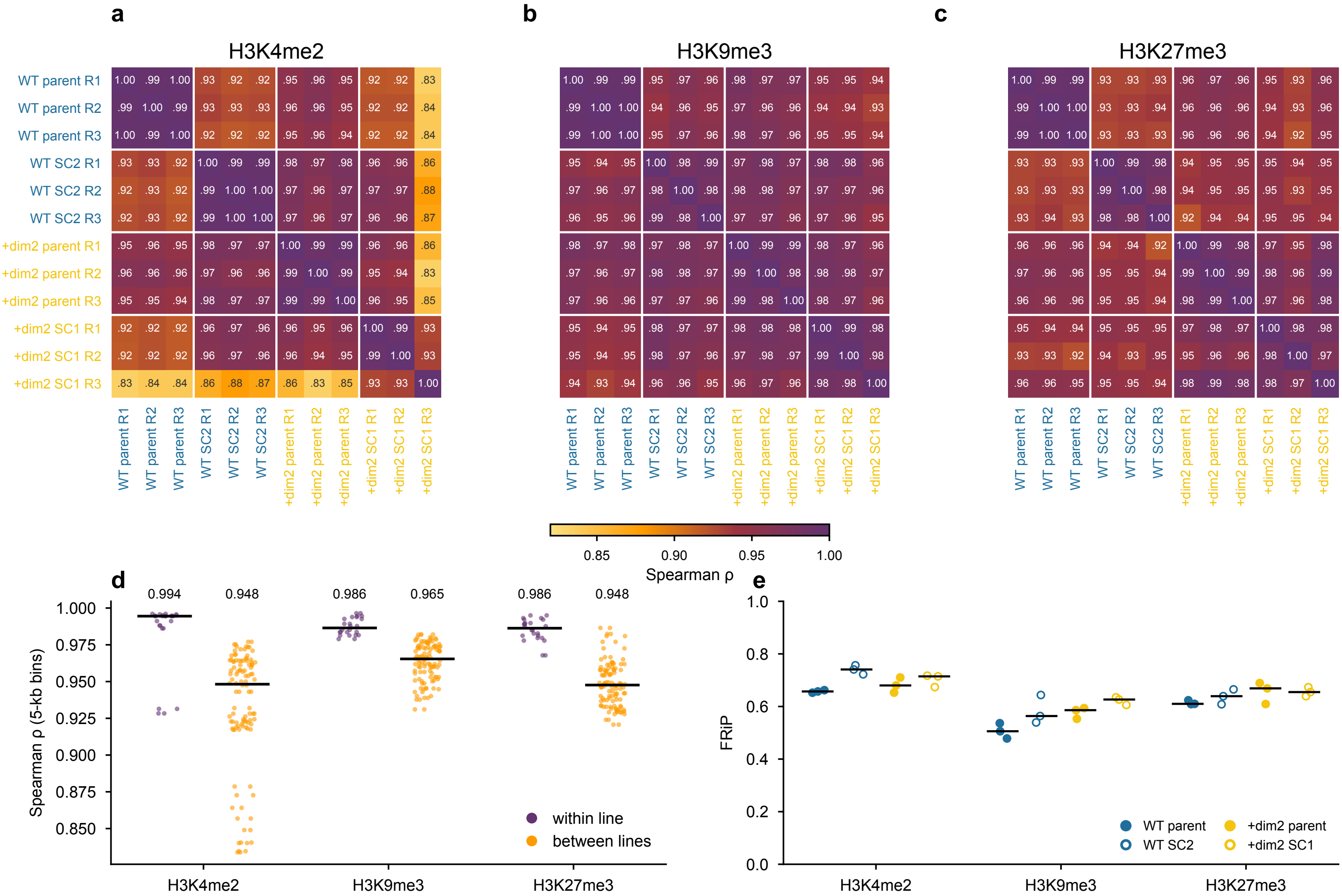



**Supplementary Figure 14. Replicate concordance and enrichment of the post-evolution ChIP-seq.** (a-c) Spearman correlation between all 12 ChIP samples (four lines × three biological replicates) of $\log_2$(ChIP/input) in 5-kb bins, computed from the 1x-normalised coverage of each sample against the input of its own line (pseudocount 0.1), on the IPO323 WT-parent assembly; one matrix per mark, H3K4me2 a); H3K9me3 b); and H3K27me3 c). Samples are ordered WT parent, WT R3 SC2, +dim2 parent, +dim2 R2 SC1; white lines separate the lines and tick labels are coloured by genotype (blue = WT/−dim2, yellow = +dim2). The colour scale starts at the lowest correlation of the figure, as all pairs exceed 0.83. d) The same correlations as points, one per sample pair, split into pairs of replicates of the same line and pairs of different lines; bar = median, printed above. e) Fraction of uniquely mapped read pairs in that sample's own MACS2 peaks (FRiP), one point per replicate, filled = parents, open = evolved single colonies; bar = median per line.
