## Supplementary Note for "A pilot-passengers LINE system generates chromatin and cis-regulatory variation in a fungal pathogen"

Supplementary Text Methods

**Supplementary Note 1 | Construction and validation of the dim2 lines**

**Supplementary Note 2. Carrying capacity and growth rate calculation**

**Supplementary Note 3 | Thresholds in TE insertion calling**

**Supplementary Note 4 | Robustness of SNP calling approach**

**Supplementary Note 5 | Sequences of the new LINE insertions and family 1058 copies**

**Supplementary Note 6 | RNA-seq procedure**

**Supplementary Note 7 | ChIP-seq procedure**

**Supplementary Note 8 | Insertion-site permutations**

**Supplementary Note 9 | Expression of genes next to new insertions and SNPs**

**Supplementary Note 10 | Transcription-factor motifs**

**Supplementary Note S11 | Phenotyping procedure**

**Supplementary Note S12 | TE insertions in natural populations**

**Supplementary Note 13 | MFS1 promoter amplicon dataset**

**Supplementary Note 1 | Construction and validation of the dim2 mutant lines**

**Cloning and transformation.** Dim2 gene knockout (IR01_48bΔ*dim2*) and complementation (ST99CH_3D7::*dim2*_IR01_26b_) constructs were assembled in a pCGEN-derived plasmids by In-Fusion HD cloning (Takara Bio) and propagated in Stellar competent *E. coli* (HST08, Takara Bio); the hygromycin resistance cassette was amplified from pES6^1^. Agrobacterium-mediated transformation of *Z. tritici* was performed as described in Meile et al. (2018)^2^. Briefly, *A. tumefaciens* AGL1 was transformed by electroporation and colonies carrying the construct were co-cultivated with *Z. tritici* cells on induction medium^3^ (10 mM K₂HPO₄, 10 mM KH₂PO₄, 40 mM MES, 2.5 mM NaCl, 2 mM MgSO₄, 0.7 mM CaCl₂, 9 µM FeSO₄ and 0.5 % (v/v) glycerol, pH 5.6-5.8) for 3 days at 18 °C and transferred to YMA (4 g L⁻¹ yeast extract, 4 g L⁻¹ malt extract , 4 g L⁻¹ sucrose; 12 g L⁻¹ agar) plate containing cefotaxime and hygromycin. Single colonies were isolated and screened as below.

**Copy-number screening by qPCR.** Genomic DNA of each candidate colony was assayed in 10 µL reactions with (SYBR Green master mix, Bio-Rad) on a LightCycler 480 (Roche), with primers specific to the hygromycin cassette and to the 18S rRNA gene as the reference^1^ (Supplementary Table 12). Amplification efficiencies were determined from standard curves of DNA concentrations 10^-2^-10^-7^ ng/ul. Each sample was run in three technical replicates per target on the same plate. The quantification cycle (Cq) was taken as the second-derivative maximum, and copy number was expressed relative to a single-copy reference line run on the same plate as 2^−ΔΔCq^, with ΔCq = Cq(HYG) − Cq(18S) and ΔΔCq = ΔCq(colony) − ΔCq(reference). The reference lines were IPO323+dim2 and IR01_26BΔdim2 which were previously confirmed single-copy by southern blot^4^. At least 3 colonies were screened per transformation. Colonies with a relative copy number near 2 or above were discarded. Integration at the target locus in these two colonies was additionally confirmed by long-read sequencing spanning the locus.

**Global 5mC by ELISA.** 5mC was detected with the anti-5-methylcytosine monoclonal antibody supplied with the 5-mC DNA ELISA Kit (Zymo Research, D5325), and the percentage of 5mC per sample was interpolated from a standard curve built from the methylated and unmethylated control DNAs of the same kit. Mean 5mC was 0.3% in 3D7 WT and 3.5% in 3D7 +*dim2*, and 4.9% in IR01_48b WT and 2.5% in IR01_48bΔ*dim2* (Supplementary Note 1, Table 1). These measurements were made before sequencing and are superseded by the per-site 5mC estimates from the HiFi data, which show the same direction of change.

**Supplementary Note 1, Table 1.** Selection of dim2 transformants used as ancestors of the evolution experiment.

| Strain | Colony | Construct | Relative HYG copy number | ELISA 5mC mean signal (%) | Outcome |
| --- | --- | --- | --- | --- | --- |
| 3D7 | WT | – | – | 0.3 | ancestor |
| 3D7 | c72 | 3D7::dim2 | 0.70-0.84 | 3.3 | not selected |
| 3D7 | c57 | 3D7::dim2 | 0.80-1.05 | 3.9 | not selected |
| **3D7** | **c13** | **3D7::dim2** | **0.88-0.95** | **5.6** | **selected** |
| IR01_48b | WT | – | – | 4.8 | ancestor |
| IR01_48b | c41 | IR01_48bΔdim2 | 1.02 | 2.4 | not selected |
| IR01_48b | c28 | IR01_48bΔdim2 | 1.70 | 3.3 | not selected |
| **IR01_48b** | **c219** | **IR01_48bΔdim2** | **0.87** | **1.8** | **selected** |
| IPO323 | WT | – | – | 1.0 | ancestor |
| IPO323 |  | IPO323::dim2 | – | 4.3 | Moller et al. 2021^3^ |
| IR01_26b | WT | – | – | 5.2 | ancestor |
| IR01_26b |  | IR01_26bΔdim2 | – | 2.2 | Moller et al. 2021^3^ |

**Supplementary Note 2. Carrying capacity and growth rate calculation**

Because the four strains and their dim2 mutants differ in growth rate, we measured the growth of each ancestor in the medium and at the starting density used for the evolution experiment and fitted a logistic model to each (Supplementary Note 2, Table 1).

**Assay.** Each ancestor was grown in GPL at 18 °C and 120 rpm from a starting density of 2.5 × 10⁵ spores mL⁻¹ in 96-well plates (four wells per line), and OD₄₀₅ was read at 0, 64, 72, 88, 96, 112, 120, 136 and 144 hpi. OD was blank-corrected per plate and time point and converted to spore density with a dilution-series calibration of the same spore suspension on a calibration plate of the same run (density = (OD - intercept) / slope)^5^.

**Fit.** Per line, the median density across wells was fitted up to the observed peak with a logistic model, N(t) = K / (1 + ((K - N₀)/N₀) e^(-rt)). N₀ was fixed at the inoculum density (2.5 × 10⁵ spores mL⁻¹); K and r were estimated by least squares on log-transformed parameters. r is the exponential-phase rate, so ln 2 / r is the minimum doubling time, which lengthens as N approaches K. The time to reach 0.9 K follows as t₉₀ = ln(9(K - N₀)/N₀)/r.

**Supplementary Note 2, Table 1.** Logistic fits of the ancestors that founded the sequenced populations.

| **Strain** | **Genotype** | **Colony** | **K (10⁷ mL⁻¹)** | **r (h⁻¹)** | **Min doubling time (h)** | **t₉₀ (d)** | **Fraction of K at 168 h** | **R²** | **Ne (10^6^ ml^-1^)** |
| --- | --- | --- | --- | --- | --- | --- | --- | --- | --- |
| IPO323 | WT (-dim2) | - | 5.32 | 0.081 | 8.6 | 3.9 | 1.00 | 0.82 | 1.93 |
| IPO323 | +dim2 | c49 | 3.53 | 0.065 | 10.7 | 4.6 | 1.00 | 0.98 | 1.79 |
| 3D7 | WT (-dim2) | - | 1.49 | 0.043 | 16.1 | 6.1 | 0.96 | 1.00 | 1.47 |
| 3D7 | +dim2 | c13 | 4.23 | 0.075 | 9.2 | 4.0 | 1.00 | 0.66 | 1.85 |
| IR01_26b | WT (+dim2) | - | 3.78 | 0.046 | 15.1 | 6.5 | 0.94 | 0.99 | 1.81 |
| IR01_26b | Δdim2 | c101 | 1.77 | 0.049 | 14.0 | 5.4 | 0.98 | 0.95 | 1.54 |
| IR01_48b | WT (+dim2) | - | 1.20 | 0.042 | 16.6 | 6.0 | 0.96 | 0.99 | 1.40 |
| IR01_48b | Δdim2 | c219 | 1.12 | 0.038 | 18.0 | 6.5 | 0.94 | 0.99 | 1.37 |

**Effective population size.** All eight ancestors had reached ≥ 94 % of their carrying capacity by 168 h, the transfer interval, so every population was at or near stationary phase when transferred. Carrying capacity spanned 1.1-5.3 × 10⁷ spores mL⁻¹ across ancestors and minimum doubling time 8.6-18.0, a 2.1-fold range, with both IR01_48b lines and the ST99CH_3D7 WT among the slowest. Even at 18.0 h the 4.6 doublings needed for 25-fold regrowth take ~84 h, well inside the seven-day interval, so growth rate was never limiting and the dilution factor set the number of generations per transfer: log₂ 25 ≈ 4.6 generations, ~116 over the experiment. Each transfer carried 1 mL of a culture at 1.1–5.3 × 10⁷ spores mL⁻¹, giving an effective population size of Ne ≈ N₀ log₂ D = 0.5–2.5 × 10⁸ for every population. At this size neutral variants are very unlikely to reach appreciable frequency by drift, and beneficial variants that have established change frequency close to deterministically ^6^.

**Supplementary Note 3 | Thresholds in TE insertion calling**

**Size window.** The pbsv^7^ identification considers insertions and deletions of 200-20,000 bp. The upper bound is not binding in this dataset: no SVs fall between 8,000 and 20,000 bp, and the next largest are ≥ 24.7 kb and are duplications and inversions rather than insertions. Those larger events contain TE sequence but are not TE insertions. The lower bound excludes novel SVs below 200 bp so fragments shorter than 200 bp were not assessed for TE origin.

**Identity and coverage.** Families are assigned from a minimap28 alignment covering ≥ 80 % of the SV at ≥ 70% identity, and by TrEMOLO^9^ from BLAST^10^ at ≥ 80 % identity over ≥ 80% of the TE length. The identity values are not on a common scale, because BLAST reports the best local high-scoring pair whereas the minimap2 alignment identity used here is computed over the whole alignment block, gap positions included; on insertions called by both, BLAST identity exceeded minimap2 alignment identity by a median of 7.3 percentage points, so an 80% BLAST threshold corresponds to about 73% on the minimap2 scale. Furthermore, the coverage criteria differ in substance, since their denominators differ: for the pbsv-arm we require 80% of the SV to match a TE consensus sequence, whereas for the TrEMOLO we limit to identified inserts which span 80% of the TE consensus. This is to ensure that we do not include larger structural variants which include TEs but are not transposition events from the pbsv-arm, and that we limit false positives from partial read mapping during the TrEMOLO identification.

**Supplementary Note 4 | Robustness of SNP calling approach**

SNPs were called with three approaches applied to the same filtered alignment and the same read-count criteria (depth >15 to 2.5x the sample’s mean nuclear depth in both the evolved sample and the parent, ≥ 4 alternative reads, allele frequency ≥ 0.10 in populations and ≥ 0.80 in single colonies): i) GATK Mutect2^11^ against the parent of the same genotype, ii) GATK HaplotypeCaller^12^ in GVCF mode with ploidy 10 and joint genotyping per strain, and (iii) the read-count criteria alone (FS > 60, SOR > 3, MQ < 40, MQRankSum < −12.5, ReadPosRankSum < −8). The three approaches produced strictly nested call sets (Mutect2 ⊆ HaplotypeCaller ⊆ read-count criteria). No site was called by Mutect2 or HaplotypeCaller alone in any sample so the approaches did not disagree about individual sites and the more permissive approaches only added calls. The approaches differ in how parental evidence is treated: only Mutect2 tests whether the alternative allele is present in the parent, whereas the other two constrain parental depth alone. Because a site with parental support is not a new mutation, Mutect2 was used for the final set.

**Supplementary Note 3, Table 1.** Variation of SNP detection from using different SNP callers.

| **Strain** | **Construct** | **Samples (n)** | **SNPs: Mutect2** | **SNPs: HaplotypeCaller** | **SNPs: read-counts** | **Not in Mutect2** |
| --- | --- | --- | --- | --- | --- | --- |
| IPO323 | – | 6 | 302-418 | 396-544 | 403-553 | 94-135 |
| IPO323 | IPO323::dim2 | 4 | 3-5 | 6-10 | 6-13 | 3-9 |
| 3D7 | – | 2 | 78-307 | 129-407 | 133-419 | 55-112 |
| 3D7 | 3D7::dim2 | 2 | 3-6 | 6-7 | 11-16 | 8-10 |
| IR01_26b | – | 6 | 2-9 | 3-11 | 3-14 | 1-7 |
| IR01_26b | IR01_26bΔdim2 | 4 | 1-3 | 2-4 | 2-7 | 1-4 |
| IR01_48b | – | 2 | 359-763 | 353-769 | 354-776 | 2-13 |
| IR01_48b | IR01_48bΔdim2 | 2 | 224-328 | 333-361 | 334-365 | 6-141 |

**Supplementary Note 5 | Sequences of the new LINE insertions and family 1058 copies**

**Sequence groups robustness checks.** Sequence groups identify distinguishable sequence variants among the insertions, and are therefore an upper bound on the number of distinct source copies. The new insertions of the IPO323 WT lines were compared all-against-all with blastn^13^ (task blastn, both strands, e-value ≤ 1e-10, no low-complexity filter) after being placed in their sense orientation. For each pair, identity was taken from the best high-scoring pair and coverage as its length divided by the length of the shorter sequence. The resulting distances, d = 1 - (identity x coverage), were clustered by average linkage and cut at d ≤ 0.05, giving 15 sequence groups and two ungrouped insertions.

The grouping is not sensitive to any of the choices involved except the distance cut-off. The partition is identical for every cut from 0.03 to 0.08. Outside it the partition changes only marginally, at 0.02 and at 0.09-012 the pair agreement with the references remains ≥ 99%. The same 15 groups are obtained under single, complete, weighted and Ward linkage; with a distance based on identity alone, cut at its own corresponding gap (d ≤ 0.01, i.e. ≥ 99% identity); and when the independent pairwise alignments are replaced by a single multiple sequence alignment of all insertions (FAMSA) with p-distances computed over columns where both sequences are non-gap.

**Supplementary Note 5, Table 1.** Sensitivity of the sequence groups to the clustering setting.

| **Check** | **Setting** | **Groups (n > 1)** | **Singletons** | **Largest group** | **Agreement (%)** |
| --- | --- | --- | --- | --- | --- |
| **Published** | **d ≤ 0.05 (identity × coverage ≥ 0.95), average linkage** | **15** | **2** | **120** | **100.00** |
| Threshold | d ≤ 0.02 | 14 | 6 | 119 | 99.48 |
| Threshold | d ≤ 0.10 | 13 | 1 | 120 | 99.00 |
| Linkage method | single | 15 | 2 | 120 | 100.00 |
| Linkage method | complete | 15 | 2 | 120 | 100.00 |
| Linkage method | weighted | 15 | 2 | 120 | 100.00 |
| Linkage method | ward | 15 | 2 | 120 | 100.00 |
| Distance definition | d = 1 − identity, cut at 0.01 (≥ 99% identity) | 15 | 2 | 120 | 100.00 |
| Alignment strategy | multiple sequence alignment, p-distance ≤ 0.02 | 15 | 2 | 120 | 100.00 |

**Supplementary Note 6 | RNA-seq details**

**Trimming and mapping.** Trimmomatic^14^: ILLUMINACLIP:2:28:10, LEADING:28, SLIDINGWINDOW:4:28, AVGQUAL:28, MINLEN:50 (90.6–93.6% of pairs retained); quality was checked with FastQC v0.12.1 and MultiQC. STAR: --sjdbOverhang 149, --genomeSAindexNbases 11, --alignIntronMin 20, --alignIntronMax 5000, --alignMatesGapMax 5000, --outFilterType BySJout, --outSJfilterReads Unique, --outFilterMultimapNmax 100, --winAnchorMultimapNmax 100; 0.6–1.8% of pairs mapped to multiple loci and none exceeded 100 loci. Sample relationships were checked by PCA of variance-stabilised counts (DESeq2)^15^, separately for genes and TE copies with ≥ 10 reads over the 12 samples, and the fraction of counts assigned to TEs was reported per sample.

**Quantification.** Each TE copy was represented with its genomic strand as a locus-level index (TElocal)16 and as a family annotation of the same copies (TEcount; same BAM files and settings)^16^ . Family-level analyses used TEcount, because TElocal reports integer copy counts, so fractional assignments of reads shared by many copies are lost on summation. Family-level DESeq2 was run with every family as a feature and with families grouped into pilot (family 1058), passengers (148, 164, 1222) and other TEs. The fraction of each copy's read pairs that mapped uniquely was used as a measure of mappability. TPM per passenger copy was calculated from TElocal counts using the gene and TE copy length. Family level TPM was calculated using the mean length of all copies per family.

**Bounds on the number of expressed copies.** To bound the number of expressed copies without relying on the EM assignment, read pairs per copy were counted with featureCounts (Subread v2.0.8; -p --countReadPairs -B -C -s 2) from uniquely mapped pairs (-Q 255; minimum number of expressed copies) and from all alignments (-M -O; maximum number of expressed copies), with ≥ 1 read pair in ≥ 2 of 3 replicates. Copies passing the unique-read count give the minimum and copies passing the all-alignment count the maximum. The set used throughout the rest of the analysis is the detection criterion of ≥ 1 CPM in ≥ 2 of 3 replicates, and the minimum and maximum show how much of the count depends on whether reads shared between near-identical copies are equally distributed to every matching copy or not considered.

**Subgroup comparisons.** The 5mC gain cut-off was fixed at +10 percentage points. Variables defining a split were excluded from the comparisons between the subgroups it separates; Δ5mC and 5mC in +dim2 were still tested where an unselected group was compared with a selected one. Each comparison was run as a compartment-stratified van Elteren test with an unstratified two-way Mann-Whitney reported alongside, correcting all tests together by Benjamini-Hochberg.

**Matched TE copies.** Matched TE copies were drawn without replacement, one per passenger copy, from the same compartment (core: chromosomes 1–13; accessory: ≥ 14), with a length ratio within 0.8-1.25 and a difference in flank TE content (0.25–2.5 kb) ≤ 0.10, the length window widened once to 0.5-2.0 where no candidate remained (seed 1).

**Supplementary Note 7 | ChIP-seq details**

**Processing.** Trimmomatic^14^: ILLUMINACLIP:TruSeq3-PE:2:30:10, LEADING:5, TRAILING:5, SLIDINGWINDOW:4:20, AVGQUAL:20, MINLEN:30. Bowtie2 was run in end-to-end mode. Multimapping pairs in the all-reads set are placed at one randomly chosen best locus. bamCoverage: RPGC normalisation with the number of non-N bases as effective genome size, 10-bp bins, reads extended to the fragment, centred and smoothed over 150 bp; bigwigCompare against the input of the same line, mapped to the same reference with the same read set. MACS2^17^: -f BAMPE, -g effective genome size, q < 0.05 (H3K4me2) and --broad-cutoff 0.1 (H3K9me3, H3K27me3); consensus regions by bedtools v2.31.1 multiinter. Replicate concordance was assessed by Spearman correlation of log2(ChIP/input) in 5-kb bins per mark between all 12 ChIP samples. Changes in consensus-peak coverage of the flanks and TE bodies were tested by paired Wilcoxon tests and compared with matched other-TE copies (Mann-Whitney).

**Mappability.** Read-based mappability was calculated as the fraction of read pairs per feature that were uniquely mapped. New insertions in the IPO323 wild type evolved line R3_SC2 (WT_R3_SC2) genome *de novo* assembly were 16-19% uniquely mappable; their unique-read values therefore come mostly from pairs anchored next to the junctions, and all-read values represent a family average.

**Normalisation.** For each line, mark and read set, the genome-wide mean of log2(ChIP/input) over 1-kb bins with unique input coverage ≥ 0.25x was subtracted and the result divided by the genome-wide s.d. (genome z). This removes uniform differences in enrichment between libraries. For comparisons between lines, positions with input coverage < 0.2x in any of the compared lines were excluded from all of them.

**ANCOVA of evolved versus parental enrichment.** Because the change after evolution depends on the starting level, the evolved level was regressed on the parental level and on site group (after ~ before + group), fitted separately for each mark and genotype with length- and compartment-matched other-TE copies as the reference level; each group coefficient is its mean difference in evolved level at a common parental level. The model was applied to the mean signal over the copy body and over flank bands (0.25-2.5 kb and 2.5-5 kb). New insertions enter the flank model as a group of their own but not the body model: their near-identical copies cannot be assigned individual body signal. Whether a group’s change differed between the lines was tested by fitting both lines jointly with starting level x line and group x line term, with standard errors clustered by site; that interaction (WT - +dim2) is reported for bodies and flanks alike. P values were Benjamini-Hochberg corrected.

**Supplementary Note 8 | Insertion-site permutations**

The unique new TE insertions of IPO323 WT (populations and single colonies) were represented as 1-bp regions on the WT-ancestor assembly, and tested with regioneR^18^ permTest (10,000 randomisations per universe, seed 1, randomizeRegions with overlaps allowed and not per chromosome, alternative = “auto”). Two universes were used: the insertions placed uniformly over the genome, and over TE bp only (mask = genome minus TE). Features were Earl Grey^19^ TE copies excluding simple repeats, low-complexity and small-RNA classes; gene bodies of the lifted annotation (exons, introns and UTRs); intergenic DNA, defined as the genome minus TEs and genes; and the WT-parent MACS2^17^ consensus peaks of H3K4me2 (narrow), H3K9me3 and H3K27me3 (broad), consensus being bp in peaks of at least two of the three replicates. TE families at the sites were tested individually against their share of TE bp by a binomial test with Benjamini-Hochberg correction, and Kimura-2P^20^ distances of the TEs at the sites were compared with those at 10,000 random TE bp positions by a Wilcoxon rank-sum test.

**Supplementary Note 9 | Expression of genes next to new insertions and SNPs**

**Targets.** Genes at the new insertions of IPO323 WT_R3_SC2 and at the new SNPs of IPO323 +*dim2*_R2_SC1 were classified strand-aware, as having a polymorphism i) inside (CDS or intron) the annotations; ii) at the 5′ end (≤ 3 kb upstream or 5′ UTR); iii) 3′ side (3′ UTR or ≤ 3 kb downstream); or iv) far upstream (3–5 kb); genes falling in more than one class were assigned in that order of priority. For each variant class, the line carrying the new variants (the carrier: IPO323 WT_R3_SC2 for insertions, IPO323 +*dim2*_R2_SC1 for SNPs) was compared with its own parent, and the line of the other genotype, which lacks these sites, served as the paired comparison. Target genes overlapping a novel duplication or deletion of the carrier were excluded, and only genes expressed in the carrier comparison (≥ 1 CPM in ≥ 2 of 3 replicates) were tested.

**Matched genes.** Candidate controls had no new insertion, no new SNP and no novel structural variant within 5 kb of the gene body. For each target, the 20 controls of the same compartment closest in percentile rank of parental expression (log10 TPM) and of TE content within 3 kb of both gene ends formed its pool.

**Tests.** For the site-level null, the new sites were placed at random 10,000 times within the same compartment and landing type (inside an annotated TE or not) and the surrounding genes classified as above. (i) Median log₂FC of the targets per class against that null (two-sided empirical P). (ii) Fixed set: five controls per target, Mann-Whitney. (iii) Paired: the same targets in the other line, which lacks the variant (Wilcoxon signed-rank). The two comparisons differ almost two-fold in the spread of their fold changes (1.4826 x MAD = 0.26 for the WT comparison, 0.51 for +dim2), so the ashr-shrunked log₂FC were standardised within each comparison as a robust z, (log₂FC - median)/(1.4826 x MAD), with the median and MAD taken over all genes passing the expression filter in that comparison (n ≈ 10,000). The median and MAD were used rather than the mead and s.d. so that the scale is set by the majority of genes that do not respond; the s.d. would let the differentially expressed genes inflate the scale against which they are then measured. (iv) Proportion of genes up against the same null. The proportion of genes up is the fraction of all tested target genes with log₂FC > 0, counts of differentially expressed genes (adjusted P < 0.05) per class are reported above the bar plots for reference.

**Supplementary Note 10 | Transcription-factor motifs**

**Motif scanning.** JASPAR 2024 CORE fungi non-redundant motifs were scanned on both strands with FIMO (p < 1 × 10⁻⁴, first-order Markov background of the IPO323 WT-parent genome). Each site was recorded with its position on the consensus and assigned to the 5′ end if it starts within the first 100 bp, to the 3′ end if it ends within the last 100 bp, and to the body otherwise.

**Enrichment between sets.** Motifs were scanned on the sequence-group consensuses of the new IPO323 WT insertions (15 groups; one of them is the fam_1058 pilot, the others passenger families) and tested for enrichment in four sequence sets: the unique new TE insertions of IPO323 WT, excluding fam_1058, one sequence per insertion; the old passenger copies of the WT parent expressed without a 5mC gain; the shared matched other-TE copies; and random windows of the nuclear chromosomes of the WT-parent assembly. Before every test, near-identical sequences within a set were collapsed to one representative, greedily from the longest, at ≥ 99 % identity over ≥ 90 % of the shorter sequence (blastn), so that the mutually near-identical new insertions do not count as independent sequences. Four tests were run with SEA^21^, which scores each sequence by its best site and applies Fisher’s exact test: new insertions against matched other TEs, new insertions against the random genome windows, old expressed copies without a 5mC gain against matched other TEs, and the same against the random windows. A motif was called enriched at q < 0.05.

**Supplementary Note 11 | Phenotyping procedure**

Inocula for *in vitro* assays were prepared from 6 to 7 day GPL cultures (50 µg mL⁻¹ kanamycin, 18 °C, 120 rpm, dark), filtered, centrifuged (3,000 × g, 10 min), counted at 1:100 and adjusted to 7.5 × 10⁵ spores mL⁻¹ in GPL (pH 6.8–7.0). Each well received 100 µL medium and 50 µL suspension; stress media were prepared at 1.5x to give final concentrations of 1 M KCl and 1 mM H₂O₂. Plates were sealed with breathable membranes and incubated for 7 d at 80% humidity in the dark. OD₄₀₅ (Tecan Spark 10M) was read at 0, 16, 24, 36, 48, 64, 72, 88, 96, 112, 120, 136 and 144 h, blank-corrected per plate and time point, and negative values were set to zero as described in Minana-Posada et al. (2025)^5^. A per-line calibration series (2.5 × 10⁵ to 7.5 × 10⁶ spores mL⁻¹, seven concentrations) at 0 h converted OD to spore density, accounting for differences in spore morphology between lines, and eAUC was calculated by the trapezoidal rule. Per line, the median density across wells was fitted up to the observed peak with a logistic model, N(t) = K / (1 + ((K - N₀)/N₀) e^(-rt)). N₀ was fixed at the inoculum density (2.5 × 10⁵ spores mL⁻¹); K (carrying capacity) and r (doubling rate) were estimated by least squares on log-transformed parameters. For fungicide assays, bixafen and propiconazole were dissolved in DMSO at 10 g L⁻¹ and diluted in water (final DMSO ≤ 0.0084% v/v); each line occupied one row of a plate across the gradient, in three replicate plates, incubated at 18 °C and 80% humidity for 96 h; one LL.4 model was fitted per line, pooling plates. For the virulence assay, plants were grown at 16 seeds per at 20 °C day / 15 °C night, 16-h photoperiod and 70% humidity, fertilised at day 11, and each pot was sprayed with 20 mL of suspension until run-off; mock plants received 0.1% Tween 20, as described in Alassimone et al. (2024)^1^. Leaves were harvested at 21 days post infection and mounted on QR-coded sheets and scanned at 1,200 dpi. The percentage of leaf area showing necrotic symptoms was quantified with septo-sympto^22^.

**Supplementary Note 12 | TE insertions in natural populations**

The TE present-absence calling in 1,570 *Z. tritici* population was retrieved from Baril et al. (2025)^23^. Individual TE insertion calls were grouped into insertion loci across isolates; reference and non-reference insertions were distinguished with the pangenome-based *Z. tritici* TE annotation^24^. Insertion frequency was the number of carrier isolates divided by 1,570. Copy-number affinity of isolates for the focal families was assessed with Pearson χ² standardised residuals of an isolate × family copy-number matrix and summarised per genetic cluster. Distances to IPO323 genes^25^ were computed with GenomicRanges^18^; an insertion was gene-proximal if it overlapped a gene model extended by 1 kb on both sides. Effectors were predicted with EffectorPv3.0^25,26^, and transporters, transcription factors, detoxification/redox enzymes, secondary-metabolism genes and CYP51 (ZtIPO323_084100) were assigned from InterProScan, GO terms and curated keywords^25^. Null models were random genomic placement (regioneR^18^ permTest, randomizeRegions; 1,000 permutations), size-matched resamples of other non-reference TE loci, and bootstraps of other LINE-family loci, stratified by core and accessory compartment. Effector proximity of the focal families was compared with other families and with families within threefold of their core copy number by family-level Wilcoxon tests. For each gene within 3 kb of a focal-family insertion, we counted independent insertion sites (loci with a maximum pairwise Jaccard index of carrier isolates < 0.5) and contributing families and ranked genes by these and by maximum insertion frequency (insertions in the top decile of their family flagged as high-frequency). The position relative to the nearest gene (promoter/5′, coding, 3′/downstream) was determined from the gene orientation.

**Supplementary Note 13 | MFS1 promoter amplicon dataset**

Amplicon consensus sequences of the *MFS1* promoter from European *Z. tritici* field isolates were obtained from Neau et al. (2026)^27^. The original collection comprised 374 field isolates collected in Northern Europe between 2020 and 2021, including 283 isolates from French field populations and additional isolates from Germany, the United Kingdom, Ireland, Lithuania, Belgium, Estonia and Denmark. French isolates were randomly selected from field populations, whereas isolates from other countries were provided by collaborators based partly on their *MFS1* promoter amplicon size or sequence. All isolates had been selected on media supplemented with terbinafine or tolnaftate. The proximal *MFS1* promoter region, approximately 500 bp upstream of the start codon, was genotyped by PCR amplification and sequencing of selected amplicons. Promoter insertion variants were classified based on amplicon size and sequence similarity to previously characterised insertions. Type IIA and IIB correspond to previously described insertions of 369 bp and 338 bp, respectively, located 471 bp upstream of the *MFS1* start codon. Four additional variants, designated IIC, IID, IIE and IIF, were identified at the same insertion site. These variants range from 267 to 337 bp and share conserved sequence regions with the IIA and IIB insertions. For the present analysis, we selected 83 European field isolates carrying type II promoter insertions for which amplicon consensus sequences were available. These sequences were compared against the curated *Z. tritici* TE consensus library to investigate their similarity to the autonomous and non-autonomous LINE families identified in this study.
